# Mitochondrial respiration constrains MYC-driven mammary tumourigenesis

**DOI:** 10.64898/2026.12.01.770046

**Authors:** Michael Kossifos, Amy Spicer, Rinu M. Rajan, Mariia Yuneva, Gyorgy Szabadkai

## Abstract

Previous work has shown that mitochondrial respiration promotes tumour cell proliferation by oxidising NADH to regenerate NAD⁺ and enable biosynthesis^1–3^. Yet not all tumours sustain high expression of oxidative phosphorylation (OXPHOS) genes as they evolve. Here we show that respiration itself can limit tumour formation by triggering apoptosis, and that overcoming this constraint is required for high OXPHOS-supported proliferation. To distinguish these opposing effects of respiration, we used the oncogene *MYC*, which stimulates mitochondrial biogenesis but can drive either proliferation or apoptosis^4–8^. In cultured mouse mammary epithelial cells with high Myc expression, elevating mitochondrial NADH oxidation induced apoptosis, even when NADH oxidation was uncoupled from proton pumping and ATP production. In MMTV–Myc mice, pronounced apoptosis followed Myc-induced increases in OXPHOS gene expression in pubertal mammary epithelial cells, but apoptosis declined while proliferation persisted in the adult gland. This decline may explain why palpable tumours arise only in adulthood despite Myc expression from embryonic development. At the same Myc dose in pubertal and adult mice, a complementary mammary specific Myc-inducible (MMTV-Myc^ERT2^) model reproduced the decline in apoptosis, with ductal expansion only in adults, suggesting that maturation makes the mammary gland permissive to early transformation. Mechanistically, although Myc expanded the nuclear-encoded mitochondrial programme, OXPHOS gene expression selectively declined during mammary maturation. In Myc-expressing cells, the OXPHOS decline coincided with a fall in *Bbc3* (PUMA) expression while *Bcl2l1* (Bcl-xL) expression remained stable, shifting the balance away from apoptosis. Accordingly, in established Myc-driven mammary tumour grafts, increasing respiratory NADH oxidation accelerated growth only when Bcl-xL was co-expressed, allowing tumours to sustain high OXPHOS. The latter pattern was evident across 4,081 human breast tumours^9,10^, where OXPHOS expression was more strongly associated with *BCL2L1* than with *BBC3*, consistent with greater anti-apoptotic protection. In separate chemotherapy cohorts^11–14^, tumours with higher OXPHOS expression were less likely to achieve a pathological complete response. Together, these findings establish that respiratory NADH oxidation constrains *MYC*-driven transformation by triggering apoptosis, but can promote tumour growth when this constraint is removed. Thus, high OXPHOS gene expression alone does not establish a therapeutic vulnerability to OXPHOS inhibition.

## Main

Ectopic *Myc* is expressed in the MMTV-Myc^16,17^ mouse mammary epithelial cells (MECs) from embryonic development, yet palpable tumours arise only in adulthood (Fig. 1a and^18,19^). Strikingly, ectopic Myc protein levels were reduced by ∼50% during the pubertal-adult (6-12 weeks) transition, without any decrease in the *Myc/Max/Mxd* network transcripts (Fig. 1b, Extended Data Fig. 1a). The amplitude of the Myc-driven transcriptional programme was reduced to around half, but it kept its overall composition without selective repression of specific Myc-target gene sets (Extended Data Fig. 1b, c). However, over the same window, the Ki-67 to cleaved caspase 3 ratio increased, due to loss of apoptosis against constant proliferation (*see Fig. 1a*), indicating that reduced apoptotic sensitivity with maintained proliferation may underlie the exit from latency in Myc-driven tumourigenesis. Confirming this hypothesis, acute induction of Myc at constant transgene dosage in a MEC-specific switchable model (MMTV-Myc^ERT2^, Extended Data Fig. 1d)^20^ reproduced this result between 6 and 12 weeks: the apoptotic response observed in the 6 week old pubertal gland was absent in the adult tissue, and proliferation was only narrowly reduced (Fig. 1c). Crucially, long-term Myc activation produced ductal expansion exclusively in the adult glands (Fig. 1c), demonstrating that MECs’ adult state provides a permissive window for tumour initiation, independent of Myc dosage.

**Figure 1.**
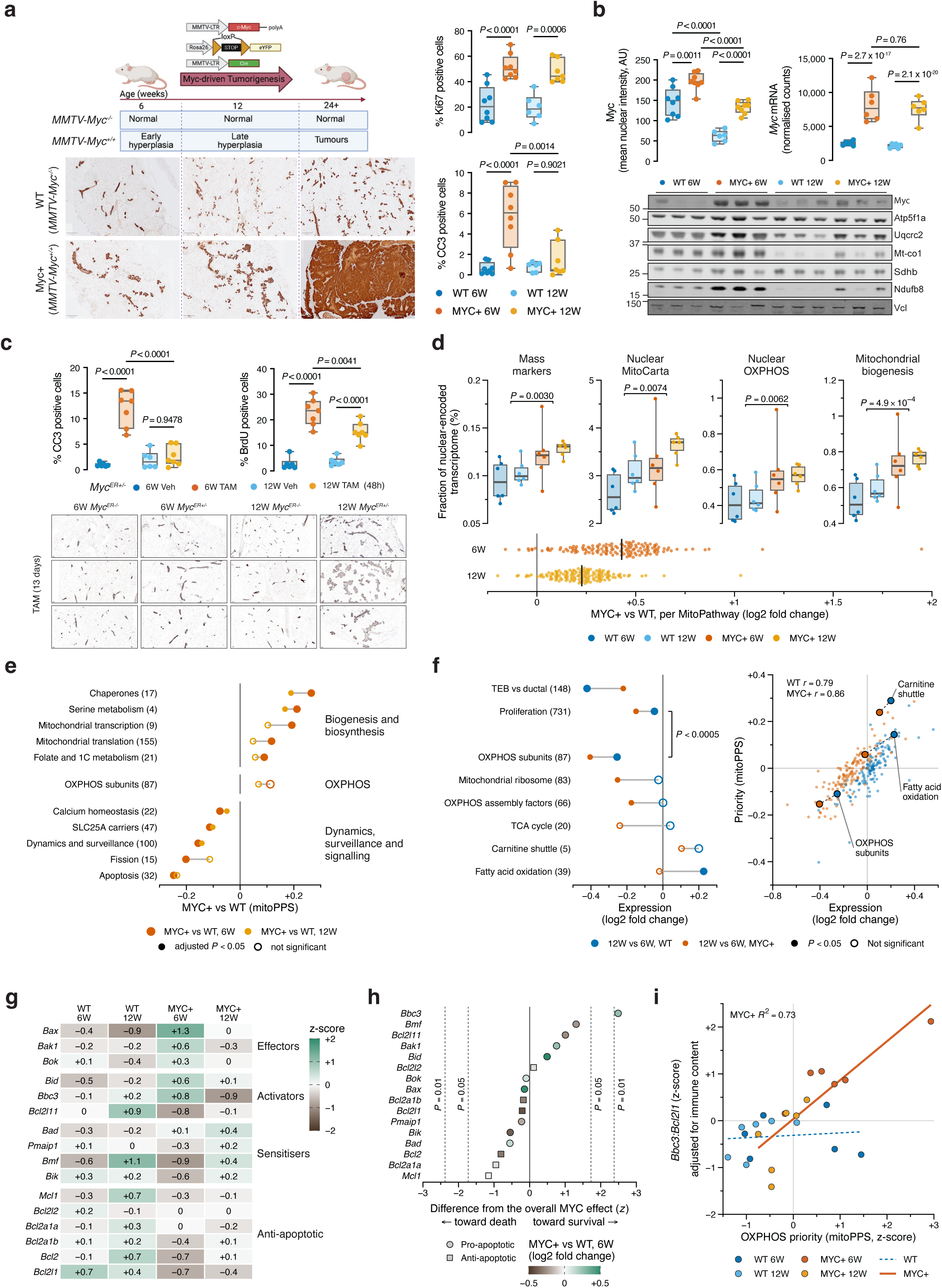
OXPHOS deprioritisation in the adult mammary gland establishes the initial window for tumourigenesis. **a**, The MMTV-Myc model: transgenes, stages of WT and Myc+ glands at 6, 12 and 24+ weeks of age (6W, 12W), representative anti-YFP stained sections, and the percentage of Ki-67-positive (top) and cleaved caspase 3 (CC3)-positive (bottom) mammary epithelial cells (MECs) (*n* = 6-8 mice per group) are shown. **b**, Myc in WT and Myc+ MECs: nuclear Myc intensity by immunofluorescence (left), Myc mRNA (right; DESeq2-normalised counts; *n* = 6-8 mice per group, *P*: DESeq2 Wald test, independent hypothesis weighting-adjusted) and immunoblots of Myc and the OXPHOS subunits in MEC lysates (bottom; one lane per mouse; vinculin (VCL), loading control; markers in kDa). **c**, Acute Myc activation in MMTV-Cre;Rosa26-LSL-Myc-ERT2 (MycER+/−) mice: percentage of CC3-positive (left) and BrdU-positive (right) MECs after 48 h of tamoxifen (TAM) or vehicle (Veh) at 6W or 12W (*n* = 6 mice per group), and representative anti-E-cadherin stained sections of *MycER*−/− and *MycER*+/− glands after 13 days of tamoxifen at 6W or 12W (each picture is an independent mouse). *P* in **a-c**: One-way ANOVA, Tukey multiple comparisons test. **d**, Mitochondrial content of the MEC transcriptome. Top, fraction of the nuclear-encoded transcriptome carried by 12 mitochondrial mass markers, 1,126 nuclear MitoCarta3.0 genes, 155 nuclear OXPHOS genes and 314 mitochondrial biogenesis genes (MitoCarta3.0 central dogma and protein import), per mouse (*n* = 6 mice per group); *P*, genotype term of a linear model of log₂ fraction on age and genotype. Bottom, Myc+ versus WT change in each of 143 nuclear MitoPathways (mean log₂ fold change of its genes) at 6W and 12W; vertical lines, medians. In **a–d**, boxes show the median and interquartile range, whiskers the minimum and maximum, and dots individual mice. **e**, Pathway priority (mitoPPS)^15^ in Myc+ vs. WT MECs at 6W and 12W for selected MitoPathways (genes per pathway in parentheses; the priority score uses those with a mapped symbol, for example 84 of the 87 OXPHOS subunits). Filled symbols, Benjamini–Hochberg-adjusted *P* < 0.05; open symbols, not significant (two-sided Welch’s t-test on per-mouse scores, adjusted across MitoPathways; *n* = 6 mice per group). **f**, Changes from 6W to 12W within each genotype. Left, expression (mean log₂ fold change of each set’s genes; genes per set in parentheses) of the terminal end bud (TEB) versus ductal signature, proliferation and mitochondrial pathways. Filled symbols, two-sided empirical *P* < 0.05 against 2,000 random gene sets of the same size and expression distribution; open symbols, not significant. Bracket, OXPHOS subunits minus proliferation in WT, tested against 2,000 paired draws of matched sets (one-sided, lower tail). Right, change in expression against change in priority (mitoPPS) of 143 nuclear MitoPathways; r, Pearson correlation. n = 6 mice per group. **g**, Expression of Bcl-2 family genes: group means z-scored per gene across all 24 mice (n = 6 mice per group). **h**, Bcl-2 family genes ranked by the distance (z) of their 12W Myc effect from the overall attenuation of Myc’s effect between 6W and 12W (0.49 times the 6W log₂ fold change); positive values, a pro-apoptotic gene lower or an anti-apoptotic gene higher than predicted. Dashed lines, two-sided empirical *P* = 0.05 and *P* = 0.01 among the 8,774 genes with a Myc effect of |log₂ fold change| ≥ 0.2 at 6W and mean normalised count ≥ 20. Circles, pro-apoptotic; squares, anti-apoptotic; fill, Myc+ versus WT log₂ fold change at 6W (*n* = 6 mice per group). **i**, *Bbc3:Bcl2l1* expression ratio (log₂, z-score) against OXPHOS priority (mitoPPS, z-score) per mouse, adjusted for immune and epithelial content; lines, slope in each genotype from a linear model with a genotype × OXPHOS priority interaction and epithelial and immune marker scores as covariates. R², Myc+ mice. Difference in slope, +0.78 (s.e. 0.25); *P* = 0.0052 (two-sided t-test) and *P* = 0.081 (one-sided, against 5,000 permutations of OXPHOS priority within each age); *n* = 12 mice per genotype.

To explore a potential permissive transcriptional mechanism, we analysed wild type (WT, MMTV-Myc-) and Myc-overexpressing (Myc+, MMTV-Myc+) MECs purified from 6- and 12-week old mammary glands. A predominant axis (PCA1) accounted for 77% of the variance across 885 gene sets, discriminating Myc+ from WT glands at both developmental stages and the axis was driven primarily by mitochondrial gene sets (Extended Data Fig. 2a-c). Myc raised mitochondrial content by 20-33%, but the Myc-induced changes were variable among the modules (Fig. 1d). To assess the relative change in each mitochondrial pathway within the nuclear-encoded mitochondrial transcriptome, we used normalised pathway priority scores (mitoPPS^15^). Myc promoted the relative representation of the proliferation coupled biogenesis and biosynthetic pathways, in the same pattern at both ages (Fig. 1e, Extended Data Fig. 2d). The pubertal–adult transition, by contrast, reshaped the compartment independently of Myc (Extended Data Fig. 2e). While total mitochondrial abundance remained constant, OXPHOS expression and priority score was significantly reduced between 6 and 12 weeks, compared to expression-matched controls; the reduction of OXPHOS was five times greater than the decline in the proliferative signature, which followed terminal end bud regression (Fig. 1f, Extended Data Fig. 2f, g). On the other hand, NADH producing catabolic arms, in particular fatty acid oxidation with the carnitine shuttle, gained priority (Fig. 1f). Overall, in the adult gland a distinct programme is implemented shaping its mitochondrial transcriptome and deprioritising OXPHOS while supporting proliferation.

While at 6 weeks Myc shifted the balance in the transcriptome toward pro-apoptotic factors, at 12 weeks Myc-driven pro-apoptotic pathways were progressively suppressed (Fig. 1g): expression of effectors and activators declined, whereas the levels of the *Bcl2l1* transcript, encoding Bcl-xL, remained stable in the Myc+ timeline. Notably, we observed the steepest decrease in the *Bbc3* transcript encoding PUMA, decreasing distinctly the PUMA/Bcl-xL transcript ratio, along with OXPHOS deprioritisation (Fig. 1h, i; Extended Data Fig. 3a, b). In parallel, *Foxo3*, a p53-independent activator of PUMA, showed the most distinct divergence between the two timelines among all evaluated PUMA related genes (Extended Data Fig. 3c). Although OXPHOS priority declined across both WT and Myc+ timelines (*see Fig. 1f*), the resulting drop in PUMA occurred specifically in the Myc+ context, indicating that developmental deprioritisation creates a permissive condition in WT tissue rather than actively suppressing PUMA, lowering its expression exclusively in the presence of Myc (Fig. 1i). Together, these findings suggested that Myc-dependent apoptosis, limiting epithelial transformation, may rely on elevated mitochondrial respiration, a state that is progressively downregulated during the pubertal-adult transition.

To confirm that the respiratory state sets the sensitivity of Myc-expressing cells to apoptosis, and to establish the Bcl-2 family members determining that sensitivity, we modelled transformation in immortalised mammary epithelial cells (iMMECs)^21^ carrying a conditional *Myc* transgene (Tre-*Myc*) and either an empty vector (EV) or Bcl-xL. Since PUMA binds every anti-apoptotic member of the Bcl-2 family^22^, we used the MMTV-Myc model’s developmental data to guide the selection. Among the pro- and anti-apoptotic expression ratios evaluated, *Bbc3:Bcl2l1* accounted for the transition from pubertal to adult stages, whereas *Bbc3:Mcl1* remained unchanged (see *Fig. 1g,h*; *Extended Data Fig. 3b*). Consequently, we selected Bcl-xL for subsequent experiments, as it represents the anti-apoptotic partner natively paired with PUMA in the gland. Indeed, consistent with the *in vivo* model, Myc induction in iMMECs raised the expression of OXPHOS subunits and induced apoptosis, which was fully prevented by Bcl-xL expression (Fig. 2a,b). To test the Myc-OXPHOS interaction orthogonally, we ectopically expressed Pgc-1α, the transcriptional master regulator of mitochondrial biogenesis, in MYAZ cells, a line derived from an MMTV-Myc mammary tumour (MYAZ12.3i^23^). Ectopic expression of Pgc-1α raised the expression of respiratory chain subunits, consistent with increased oxygen consumption (OCR) (Fig. 2c, Extended Data Fig. 4a-c). In parallel, Pgc-1α induced PUMA, followed by apoptosis and lower proliferation rate (Fig. 2d,e, Extended Data Fig. 4d). In a similar manner, Pgc-1α elevated PUMA expression in iMMECs independently of Myc, yet cell death occurred only following Myc induction, confirming that the combined action of Myc and mitochondrial respiration is required for apoptosis induction (Fig. 2f, g).

**Figure 2.**
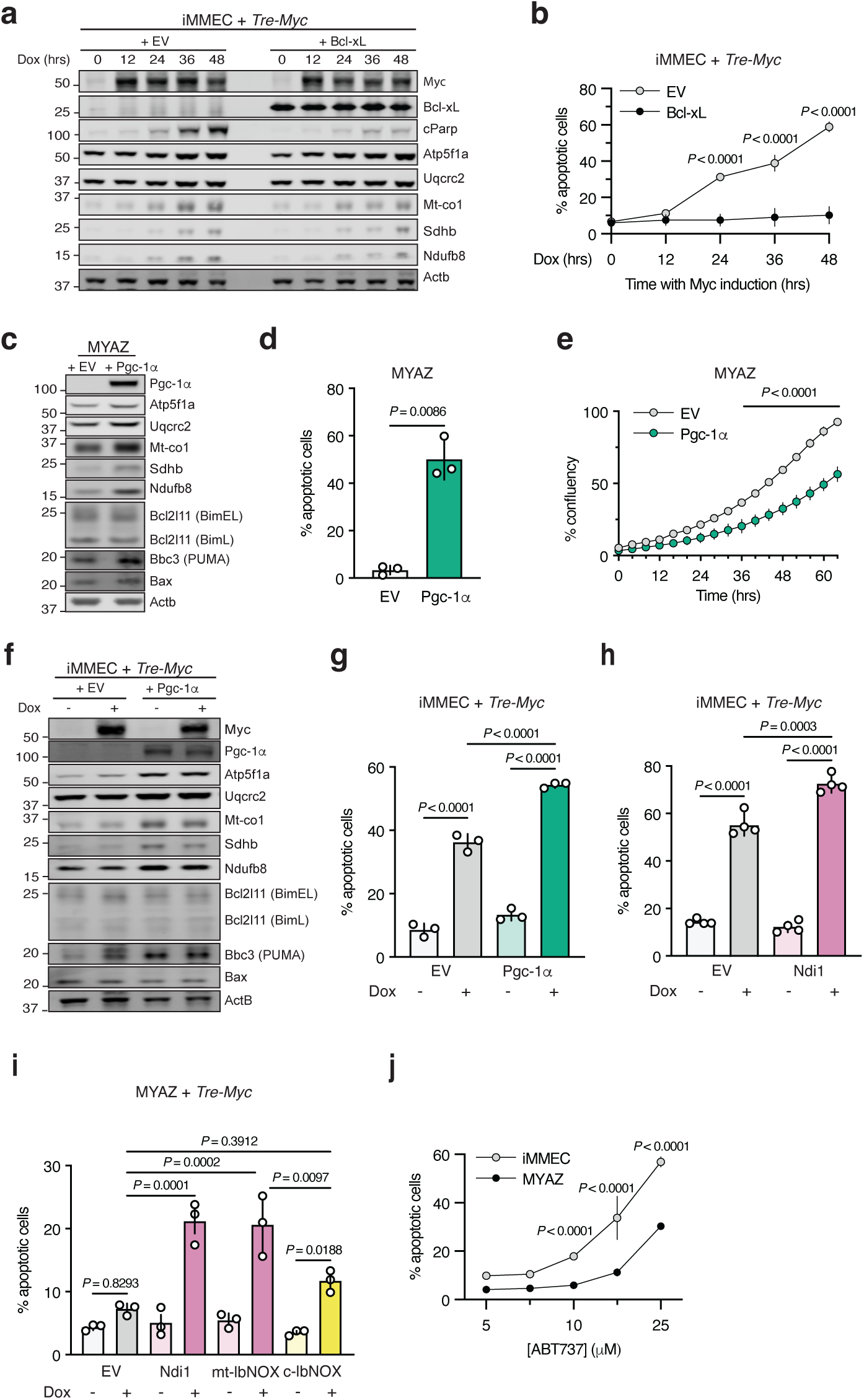
OXPHOS drives apoptosis in Myc expressing MECs via NADH oxidation. **a**, Immunoblots of Myc, Bcl-xL, cleaved Parp (cParp) and the indicated OXPHOS subunits in iMMECs carrying a doxycycline-inducible Myc transgene (iMMEC + Tre-Myc) together with an empty vector (EV) or Bcl-xL, over 48h of doxycycline (Dox); Actb, loading control; markers in kDa (*n* = 3, representative blot shown). **b**, Percentage of apoptotic cells in the lines shown after 48h of Dox; *n* = 3 biological replicates; P, two-way ANOVA with Šídák’s multiple comparisons test, EV versus Bcl-xL at each time. **c**, Immunoblots of Pgc-1α, OXPHOS subunits, Bcl2l11 (BimEL and BimL), Bbc3 (PUMA) and Bax in MYAZ cells, carrying EV or Pgc-1α (*n* = 3, representative blot shown). **d**, Percentage of apoptotic MYAZ cells carrying EV or Pgc-1α; *n* = 3 biological replicates; P, unpaired t test with Welch’s correction. **e**, Confluency of the lines in **d** over 64 h; mean ± 95% confidence interval; *n* = 4; P, unpaired t tests at each time with a two-stage step-up false discovery rate procedure, over the times the bar spans. **f**, Immunoblots of Myc, Pgc-1α, OXPHOS subunits, Bcl2l11 (BimEL and BimL), Bbc3 (PUMA) and Bax in iMMEC + Tre-Myc cells carrying EV or Pgc-1α, without (−) or with (+) Dox for 48 h; Actb, loading control (*n* = 3). **g**, Percentage of apoptotic iMMEC + Tre-Myc cells carrying EV or Pgc-1α, without or with Dox for 48 h; *n* = 3 biological replicates. **h**, As in **g**, for cells carrying EV or Ndi1; *n* = 4 biological replicates. **i**, Percentage of apoptotic MYAZ + Tre-Myc cells carrying EV, Ndi1, mitochondrial *Lb*NOX (mt-*Lb*NOX) or cytosolic *Lb*NOX (c-*Lb*NOX), without or with Dox for 48 h; *n* = 3 biological replicates. **j**, Percentage of apoptotic iMMEC and MYAZ cells after 48h of ABT-737 at 5 to 25 µM; *n* = 3 biological replicates; P, mixed-effects analysis, iMMEC versus MYAZ at each concentration. In **b**, **d** and **g**–**j**, mean +/- standard deviation; dots in **d** and **g**–**i** are individual replicates. *P* in **g**–**i**, two-way ANOVA with Tukey’s multiple comparisons test.

To determine which downstream consequence of elevated OXPHOS, such as NADH oxidation, shifts in mitochondrial membrane potential (ΔΨm) or altered ATP generation, triggers apoptosis in Myc-expressing cells, we next performed targeted redox manipulations. Expression of Ndi1, a rotenone-insensitive yeast NADH dehydrogenase^24^, raised basal and ATP linked OCR and the ATP/ADP ratio, whilst lowering both the ΔΨm and the matrix NADH/NAD⁺ ratio (Extended Data Fig. 4e-g). In iMMECs, Ndi1 induced apoptosis only following Myc induction (Fig. 2h). In MYAZ cells, Ndi1 expression also only triggered significant cell death when Myc expression was further elevated (Fig. 2i), indicating that an adaptive threshold had to be surpassed for NADH oxidation induced apoptosis. Indeed, MYAZ cells remained tolerant to BH3 mimetic ABT-737 concentrations that proved lethal to iMMECs (Fig. 2j). To separate the oxidation of NADH from its coupling to ATP synthesis, we next expressed the water forming oxidase *Lb*NOX in either the mitochondrial matrix or the cytosol of MYAZ cells^25^. Similarly to Ndi1, mitochondria-targeted *Lb*NOX induced significant cell death only when Myc levels were further elevated, whereas the cytosolic variant produced a markedly less pronounced effect (Fig. 2i), localising the NADH oxidation target in the mitochondrial compartment.

Together, these manipulations identify mitochondrial NADH oxidation as an apoptotic trigger in Myc-expressing cells. Neither Ndi1 nor *Lb*NOX increased mitochondrial content, mitochondrial *Lb*NOX oxidises NADH without directly generating a proton motive force or driving ATP synthesis, and Ndi1 and Pgc-1α induced apoptosis despite opposite effects on membrane potential (ref.^26^ and Extended Data Fig. 4f). PUMA upregulation alone was insufficient to account for the death response: in iMMECs, Pgc-1α raised PUMA in the absence of Myc induction but induced apoptosis only upon Myc induction (*see Fig. 2f,g*). These findings support a model in which Myc establishes a pro-apoptotic state (*see Fig. 1g-i*) that renders cells vulnerable to mitochondrial NADH oxidation, independently of its coupling to ATP production. We therefore predicted that maintaining high OXPHOS in established Myc-driven tumours would require protection from apoptosis.

We tested this hypothesis by evaluating survival in cellular and orthotopic mouse tumour models with varying Myc and OXPHOS levels to uncover the required survival state. *In vitro*, we kept iMMEC-Tre-Myc cells under sustained Myc induction either in the absence (empty vector control) of presence of ectopic Bcl-xL expression, until resistance to cell death was acquired (Fig. 3a). Survivors carrying an empty vector had lowered their OXPHOS subunits and their PUMA levels, whilst cells carrying Bcl-xL kept both raised (Fig. 3b). Myc levels remained constant across both groups, thus the reduced OXPHOS expression reflects selective pressure rather than driver loss or culture-induced drift. (Fig. 3c). The reduction in OXPHOS as a mechanism to protect from Myc-induced apoptosis was further supported by iMMECs overexpressing Pgc-1α. These cells, due to low level of stress and apoptosis (*see Fig. 2f, g*), reached the same state after several passages, lowering OXPHOS, PUMA, Bax together with apoptotic sensitivity (Fig. 3d, e). On the other hand, the Myc-adapted MYAZ cells surviving Pgc-1α induced apoptosis took a further route of survival, lowering *Cdkn2a/p19ARF* and *Cdkn1a* (Fig. 3f).

**Figure 3.**
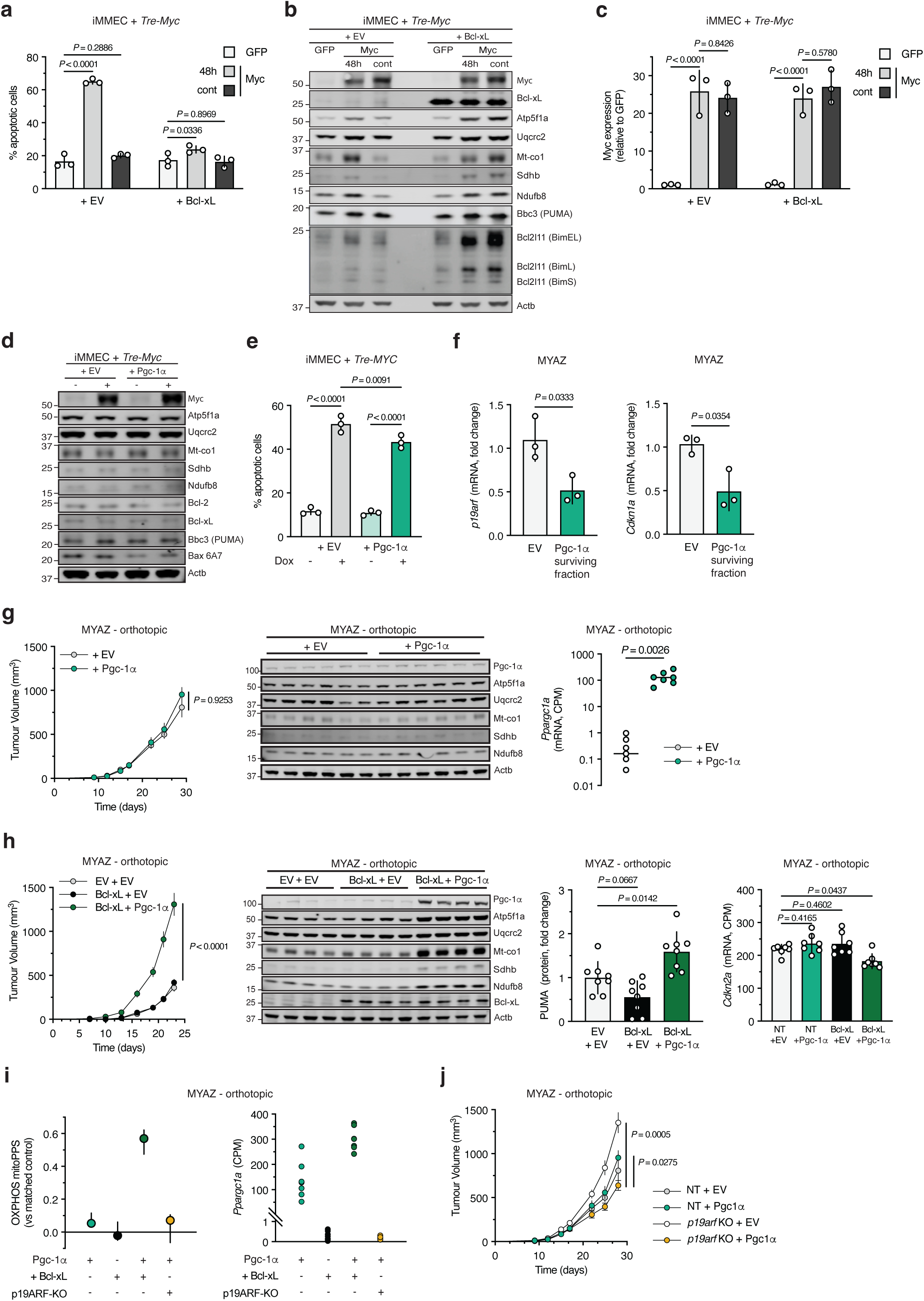
High Myc and OXPHOS levels during tumour progression are associated with a disrupted apoptotic machinery. **a**, Percentage of apoptotic iMMEC + Tre-Myc cells carrying an empty vector (EV) or Bcl-xL, after induction of GFP control or Myc for 48 h, or of Myc continuously (cont; 14 days); *n* = 3 biological replicates; P, two-way repeated-measures ANOVA with Dunnett’s test against GFP within each vector. **b**, Immunoblots of Myc, Bcl-xL, the indicated OXPHOS subunits, Bbc3 (PUMA) and Bcl2l11 (BimEL, BimL and BimS) in the cells shown in **a**; Actb, loading control; markers in kDa (*n* = 3). **c**, Myc expression relative to GFP controls in the cells shown in **a**; *n* = 3 biological replicates; P, two-way repeated-measures ANOVA with Tukey’s multiple comparisons test. **d**, Immunoblots of Myc, OXPHOS subunits, Bcl-2, Bcl-xL, Bbc3 (PUMA) and Bax 6A7 in iMMEC + Tre-Myc cells carrying EV or Pgc-1α, without (−) or with (+) Dox (*n* = 3). **e**, Percentage of apoptotic cells of the lines in **d** after they had been passaged for 7 days, without or with Dox for 48 h; *n* = 3 biological replicates; P, two-way ANOVA with Tukey’s multiple comparisons test. **f**, *p19arf* and *Cdkn1a* mRNA in MYAZ cells carrying EV and in the surviving fraction of cells carrying Pgc-1α, as fold change relative to EV (RT–qPCR); *n* = 3 biological replicates; P, unpaired t test with Welch’s correction. **g**, Orthotopic MYAZ tumours carrying EV or Pgc-1α. Left, tumour volume (*n* = 10–11 mice per group; P, mixed-effects analysis with Šídák’s multiple comparisons test, at the last day shown). Middle, immunoblots of Pgc-1α and OXPHOS subunits in those tumours; Actb, loading control (*n* = 3). Right, *Ppargc1a* mRNA in the tumours (*n* = 7 randomly chosen tumours per group; line, median; P, unpaired t test with Welch’s correction). **h**, Orthotopic MYAZ tumours carrying EV + EV, Bcl-xL + EV or Bcl-xL + Pgc-1α. Left, tumour volume (*n* = 7-8 mice per group; P, two-way repeated-measures ANOVA with Dunnett’s test against EV + EV). Middle, immunoblots as in **g**, with Bcl-xL (*n* = 3). Right, PUMA protein (*n* = 8 tumours per group) and *Cdkn2a* mRNA (*n* = 7 tumours per group, in the four groups shown); P, one-way ANOVA with Dunnett’s test against EV + EV. **i**, Left, OXPHOS priority (mitoPPS) in orthotopic MYAZ tumours of the arms shown beneath, as the difference of medians from each arm’s own matched control; bars, the 2.5th to 97.5th percentiles of 5,000 bootstrap resamples of that difference (see Methods). Right, *Ppargc1a* mRNA in the same tumours, one symbol per tumour. *n* = 7 tumours per arm in both. **j**, Volume of orthotopic tumours of MYAZ cells carrying EV or Pgc-1α, in non-targeted (NT) or *p19arf*-knockout cells; *n* = 10–11 mice per group; P, mixed-effects analysis with Tukey’s multiple comparisons test, at the last day shown. In **a**, **c**, **e**, **f** and the right-hand graphs of **h**, bars show mean +/- standard deviation and dots are individual replicates or tumours. In the left-hand graphs of **g** and **h**, and in **j**, data are mean +/- s.e.m.

In order to investigate if tumours follow the same trajectory *in vivo*, Pgc-1α-expressing MYAZ cells were orthotopically implanted into the mammary fat pad, with apoptotic checkpoint blockades introduced either at the mitochondrial level through Bcl-xL overexpression, or at the nuclear level via p19^ARF^ knockout. In the parental controls (MYAZ), the *Ppargc1a* transcript remained present at the endpoint, but Pgc-1α protein expression was silenced; consequently, OXPHOS subunits were unchanged, and growth matched control tumours (Fig. 3g). Conversely, similarly to the *in vitro* models, co-expression of Bcl-xL allowed sustained Pgc-1α expression with both OXPHOS subunits and PUMA levels increased, and the tumours expanded beyond both control groups (Fig. 3h). Transcriptomic analysis across all cohorts indicated that full *Ppargc1a* expression and OXPHOS priority was retained only in Bcl-xL overexpressing cohorts (Fig. 3i). *Cdkn2a* also fell in the BclxL-Pgc-1α expressing tumours (Fig. 3h), but the p19^ARF^ KO cohort suppressed the *Ppargc1a* transcript, indicating that blocking this checkpoint failed to preserve OXPHOS activity (Fig. 3i). Moreover, Pgc-1α expression removed the growth advantage the p19^ARF^ KO conferred on its own (Fig. 3j).

In summary, these findings demonstrated that while overcoming the Myc-OXPHOS barrier in early tumourigenesis requires the downregulation of OXPHOS during the pubertal-to-adult transition, further progression of high-OXPHOS-coupled tumours^1–3^ can be supported by direct inhibition of the apoptotic cascade. The maintenance of high OXPHOS depended on Bcl-xL mediated inhibition, revealing a distinct mitochondrial antiapoptotic requirement rather than a broad mechanism, such as the generalized blockade of the p19^ARF^ checkpoint. Thus, we hypothesized that more aggressive tumour states coupled to high-OXPHOS, including tumour progression and metastasis, ultimately rely on overcoming the apoptotic trajectory at the mitochondrial checkpoint.

To test this hypothesis, we first evaluated the effect of Bcl-xL in *in vivo* metastatic settings. We used the Pgc-1α + Bcl-xL model, where Bcl-xL expression allowed full-dose retention of the *Ppargc1a* transgene in the orthotopic tumours (*see Fig. 3i*). Upon intravenous administration, Pgc-1α-expressing MYAZ cells co-expressing Bcl-xL increased the pulmonary metastatic burden relative to both Bcl-xL and the control (EV-EV) cohorts (Fig. 4a). Notably, spontaneous metastatic dissemination from orthotopic lesions was attenuated, potentially due to diminished Twist^28,29^, its transcriptional targets Mmp2 and Mmp9, and a reduced amount of circulating tumour cells (Extended Data Fig. 5a-e). Thus, elevated OXPHOS promoted Myc expressing tumour colonisation and growth at secondary sites, even though Pgc-1α, via distinct actions, constrained intravasation from the primary tumour. To ask whether the oxidation of matrix NADH alone carries the pro-metastatic effects, we expressed Ndi1 in the orthotopic model. Ndi1 expression resulted in reduction of primary tumour growth, reducing also the spontaneous lung metastasis burden (Fig. 4b, c). To distinguish whether impaired colonisation or impaired growth after seeding is responsible for the anti-metastatic effect of Ndi1, we injected the cells intravenously. Colonisation over the first two weeks was similar between groups, whilst control cells subsequently outgrew the Ndi1 expressing cells and reached a significantly greater burden at the endpoint (Fig. 4d). Importantly, co-expression of Bcl-xL successfully restored primary tumour growth, surpassing the levels observed in EV-Ndi1, EV-EV, and Bcl-xL-EV tumours, and neutralised the metastatic impairment (Fig. 4b, c). Overall, these results confirmed that high-OXPHOS-coupled tumour progression and metastasis is enabled by Bcl-xL mediated blockade of apoptosis, driven by matrix NADH oxidation.

**Figure 4.**
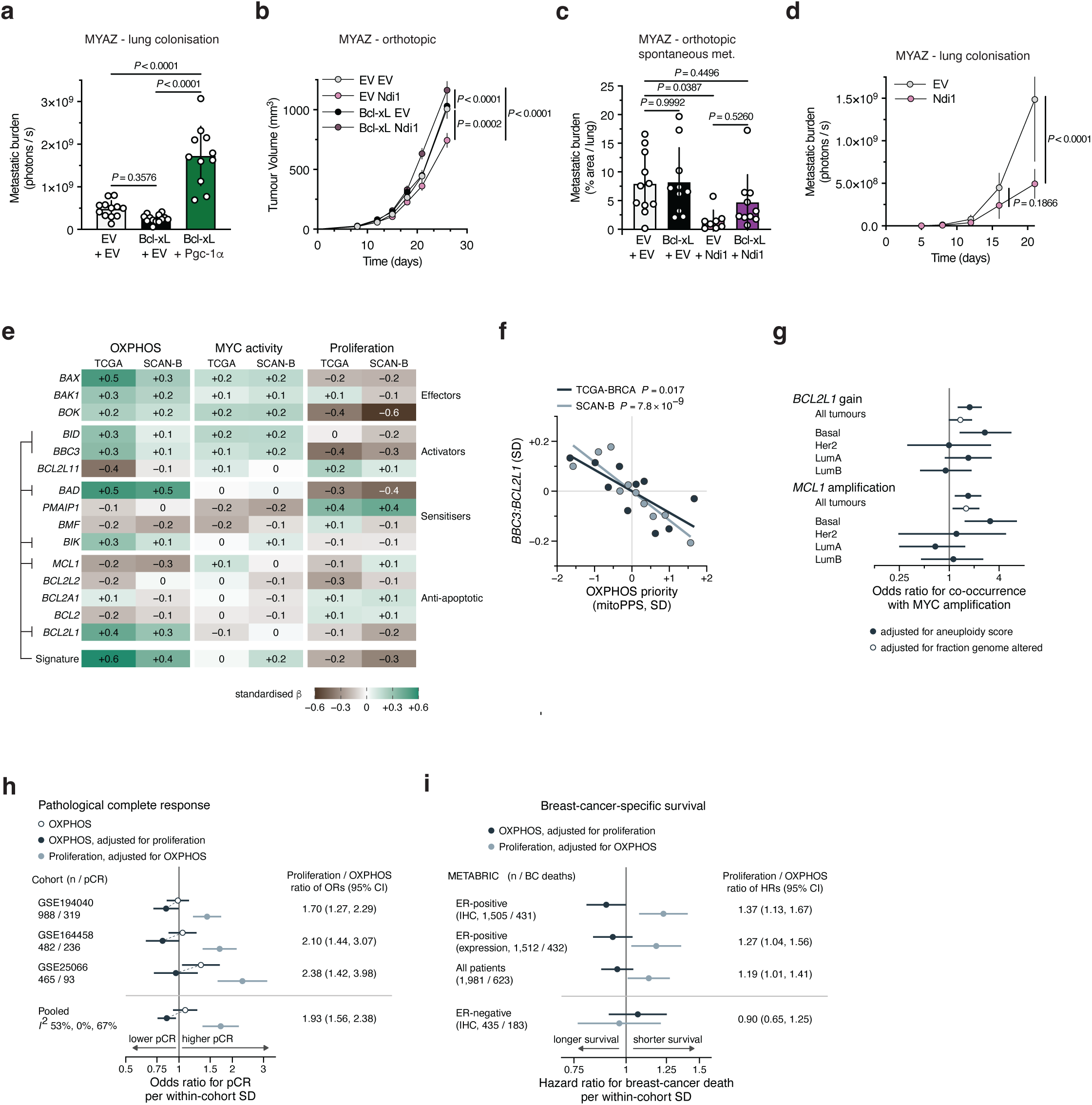
OXPHOS coupling to apoptotic regulation extends from mouse to human breast tumours beyond its association with proliferation. **a**, Lung colonisation by MYAZ cells carrying EV + EV, Bcl-xL + EV or Bcl-xL + Pgc-1α, 21 days after intravenous injection, as bioluminescence (see Methods); *n* = 11-13 mice per group. **b**, Volume of orthotopic tumours of MYAZ cells carrying EV + EV, EV + Ndi1, Bcl-xL + EV or Bcl-xL + Ndi1; *n* = 11-12 mice per group; P, mixed-effects ANOVA analysis. **c**, Spontaneous lung metastasis from the tumours in **b**, as the percentage of lung area, *n* = 11, 10, 8 and 10 mice. **d**, Lung colonisation by MYAZ cells carrying EV or Ndi1 over 21 days after intravenous injection, as bioluminescence (see Methods); *n* = 6–11 mice per group; P, mixed-effects ANOVA analysis, EV versus Ndi1 at each time. **e**, Heatmap of fifteen BCL-2 family genes, grouped by function, and a signature of six of them, in human breast tumours: TCGA-BRCA (n = 938) and SCAN-B (*n* = 3,143). Cells give the standardised regression coefficient, of the gene on OXPHOS level, on MYC activity and on proliferation, from one linear model per gene carrying all three together with intrinsic subtype, tumour purity and leukocyte fraction in TCGA-BRCA (Methods). **f**, PUMA relative to BCL-xL (*BBC3:BCL2L1*) against OXPHOS priority (mitoPPS) in the same tumours (n as in **e**), both in within-cohort standard deviations and both adjusted for MYC activity, proliferation and the covariates in **e**; lines, the fitted slope in each cohort; P, two-sided t test of that slope. **g**, Odds ratios for *BCL2L1* gain and for *MCL1* amplification occurring together with *MYC* amplification in TCGA-BRCA (*n* = 1,043), from logistic models adjusted for aneuploidy score (filled) or for fraction genome altered (open), and, beneath each gene, the PAM50 subtypes other than Normal-like (*n* = 35) adjusted for aneuploidy score; copy number from GISTIC calls (see Methods). **h**, Odds ratios for pathological complete response (pCR) per within-cohort standard deviation of the OXPHOS score and of the proliferation score, in three neoadjuvant chemotherapy cohorts (n and the number reaching pathological complete response are given for each). Open circles, OXPHOS; dark circles, OXPHOS adjusted for proliferation; light circles, proliferation adjusted for OXPHOS. Pooled, inverse-variance meta-analysis, with I² given for the three in that order. Right, the ratio of the proliferation to the OXPHOS odds ratio within each adjusted model. **i**, Hazard ratios for breast-cancer death per within-cohort standard deviation of the same scores in METABRIC, in the strata shown (n and the number of breast-cancer deaths are given for each); keys as in **h**; right, the ratio of the two hazard ratios within each model. In **a** and **c**, bars show the mean, error bars the standard deviation and dots individual mice; P, one-way ANOVA with Tukey’s multiple comparisons test. In **b** and **d**, data are mean +/- s.e.m. In **g**–**i**, bars are 95% confidence intervals and the axis is logarithmic.

Consequently, established human cancers exhibiting elevated MYC expression and high OXPHOS were predicted to execute a transcription programme that restricts pro-apoptotic activities. Given the observed correlation of OXPHOS with both MYC activity and cell proliferation (Extended Data Fig. 6a), we evaluated its relationship to apoptotic regulation by adjusting for both parameters simultaneously (Fig. 4e). In TCGA-BRCA^9^ (*n =* 938) and SCAN-B^10^ (*n* = 3,143), we screened twelve BH3-only and anti-apoptotic BCL-2 family genes. Six of the eleven mitochondrial family members consistently correlated with OXPHOS, defining a specific OXPHOS-linked apoptotic expression profile: *BCL2L1* (BCL-xL) increased in parallel with the apoptotic activators *BBC3* (PUMA) and *BID*, as well as the sensitiser genes *BAD* and *BIK*, whereas *MCL1* expression declined (Fig. 4e). Thus, the positive association of OXPHOS with pro-apoptotic genes was accompanied by a selective, rather than uniform, anti-apoptotic signature.

Notably, *BCL2L1* showed a stronger association with OXPHOS than *BBC3*, in both cohorts (Fig. 4f, Extended Data Fig. 6b), consistent with the predicted anti-apoptotic protection. This contrasted with the Myc-expressing mouse gland at puberty (6 weeks), where PUMA rose relative to BCL-xL with OXPHOS priority (*see Fig. 1i*), and paralleled the orthotopic MYAZ mouse tumours that sustained high OXPHOS alongside BCL-xL (*see Fig. 3h,i*). Although *BAD* rose more steeply than *BCL2L1*, *BAD* activity is restrained by survival-signal-dependent phosphorylation^31^, making its expression a less direct indicator of pro-apoptotic activity than that of the predominantly transcriptionally regulated PUMA^32^. Moreover, PUMA binds both BCL-xL and MCL1^22^, but only *BCL2L1* rose with OXPHOS. MCL1’s reported support of respiration in breast cancer stem cells involves a mitochondrial function separable from its anti-apoptotic role^33^. In our analysis, MYC-amplified tumours showed enrichment of *BCL2L1* co-amplification across breast cancer subtypes, whereas *MCL1* co-amplification was restricted to the basal subtype (Fig. 4g). Altogether, this pattern suggests preferential protection by BCL-xL rather than MCL1, consistent with the BCL-xL dependence and insensitivity to MCL1 inhibition reported in persistent OXPHOS-high triple-negative breast cancer cells^34^.

In both human cohorts, regression models that jointly assessed OXPHOS, MYC activity and proliferation, with adjustment for intrinsic subtype, showed that the six-gene apoptotic signature was positively associated with OXPHOS but negatively associated with proliferation (Fig. 4e). *BBC3* and *BCL2L1* each showed this contrast. The mouse studies implicated these genes in different ways: during mammary maturation, *Bbc3* declined in parallel with OXPHOS priority whilst *Bcl2l1* expression remained stable; in orthotopic tumours, Bcl-xL co-expression supported growth under high OXPHOS. In the human cohorts, the apoptotic signature correlated less strongly with MYC activity when the MYC score included a higher proportion of proliferation-associated genes (Extended Data Fig. 6a,c). Within both MYC-low and MYC-high groups, however, OXPHOS-high tumours had higher signature scores than OXPHOS-low tumours, even after adjustment for proliferation (Extended Data Fig. 6d). Thus, the link between OXPHOS and apoptotic regulation extended beyond the experimental Myc-driven setting: in human breast tumours, the expression signature tracked OXPHOS after accounting for both MYC activity and proliferation.

Previous studies have linked OXPHOS to chemotherapy-persistent states and recurrence in triple-negative breast cancer^35,36^. Having distinguished the OXPHOS-associated apoptotic signature from proliferation, we asked whether OXPHOS and proliferation also differed in their associations with chemotherapy response. Across three neoadjuvant chemotherapy cohorts^11,12,14^ comprising 1,935 patients the two scores were positively correlated, and OXPHOS alone showed no consistent association with pathological complete response. When modelled together, however, higher OXPHOS was associated with lower odds of complete response in all three cohorts (pooled odds ratio per standard deviation, 0.85), whereas higher proliferation was associated with higher odds. Direct comparison supported this difference in each cohort (pooled ratio of proliferation to OXPHOS odds ratios, 1.93; 95% CI, 1.56–2.38; Fig. 4h). We next asked whether OXPHOS and proliferation also differed in their associations with breast cancer-specific survival in METABRIC^37^ (*n* = 1,981). In ER-positive disease, higher proliferation was associated with shorter survival, whereas OXPHOS showed no clear association (Fig. 4i). As for chemotherapy response, direct comparison supported a difference between the two associations, further distinguishing OXPHOS from proliferation.

Together, these findings show that OXPHOS can constrain as well as support mammary tumour growth. In experimental models, mitochondrial NADH oxidation triggered apoptosis when Myc was sufficiently high, whereas Bcl-xL protection allowed tumours to sustain high OXPHOS and promoted orthotopic growth and lung colonisation. In human breast tumours, OXPHOS tracked an apoptotic gene-expression signature after adjustment for MYC activity and proliferation, extending this association beyond the Myc-driven models. OXPHOS and proliferation also had opposing associations with chemotherapy response when modelled together: higher OXPHOS was associated with lower odds of pathological complete response, whereas higher proliferation was associated with higher odds. Although respiratory dependence has been demonstrated in chemotherapy-resistant breast cancer models^35,36^, high OXPHOS expression alone does not establish such dependence. Inhibiting respiration may therefore limit its biosynthetic support for growth but also relieve an apoptotic constraint where that constraint remains active.

## Methods

### Animals and in vivo procedures

#### Ethics and husbandry

All animal experiments were approved by the Francis Crick Institute local ethics committee and carried out under UK Home Office project licence P609116C5, in accordance with the Animals (Scientific Procedures) Act 1986 and its associated codes of practice. Mice were bred and maintained under specific-pathogen-free conditions at the Francis Crick Institute Biological Research Facility, on a 12 h light/12 h dark cycle, with food and water available ad libitum. Only female mice were used. Mice were monitored throughout for adverse effects and were culled if they showed signs of distress or poor health, weight loss exceeding 20% of baseline, or weight loss exceeding 15% within 72 h. Mice carrying mammary tumours were culled when the largest tumour reached 15 mm in diameter.

#### Strains

The following mouse strains were used: MMTV-Myc, Tg(MMTV-Myc)141-3Led (MGI:2447500, The Jackson Laboratory); MMTV-Cre, Tg(MMTV-cre)4Mam (RRID:IMSR_JAX:003553, The Jackson Laboratory); Rosa26-LSL-eYFP, Gt(ROSA)26Sor-tm1(EYFP)Cos (MGI:2176166, RRID:IMSR_JAX:006148, The Jackson Laboratory); and Rosa26-LSL-CAG-MYCER-T2, Gt(ROSA)26Sor-tm3(CAG-MYC/ERT2)Gev (MGI:7464360), provided by G. Evan on a C57BL/6 background and backcrossed for at least ten generations onto FVB/NJ. Wild-type FVB/NJ and NOD.Cg-Prkdc-scid Il2rg-tm1Wjl/SzJ (NSG) females were obtained from the Francis Crick Institute core breeding colonies.

#### Spontaneous mammary tumours in MMTV-Myc mice

MMTV-Myc mice were crossed with MMTV-Cre mice, and the resulting MMTV-Myc; MMTV-Cre mice were crossed with Rosa26-LSL-eYFP mice and backcrossed onto a pure FVB/NJ background, to generate MMTV-Cre; Rosa26-LSL-eYFP; MMTV-Myc+ females and MMTV-Cre; Rosa26-LSL-eYFP; MMTV-Myc− littermates. Females were monitored for tumour formation and once tumours were palpable they were measured twice weekly with callipers and tumour volume was calculated as (length × width²)/2. Mice were killed at either the desired age, or when the largest tumour reached 15 mm in diameter. At collection fat pads were fixed in 10% neutral buffered formalin (NBF) for 24 hrs. Tumours were divided and the parts were either snap frozen or fixed for 24 hrs in 10% NBF.

#### Acute and sustained MycER-T2 activation in the mammary gland

MMTV-Cre mice were crossed with Rosa26-LSL-CAG-MYC^ERT2^ mice to generate MMTV-Cre; Rosa26-LSL-CAG-MYC^ERT2+/−^ females, in which the loxP-stop-loxP cassette is excised in the mammary epithelium, together with MMTV-Cre; Rosa26-LSL-CAG-MYC^ERT2−/−^ littermate controls, on an FVB/NJ background. For acute activation, MMTV-Cre Rosa26-LSL-CAG-MYC^ERT2−/+^ females aged 6 or 12 weeks received tamoxifen dissolved in corn oil (10 mg ml⁻¹) or vehicle (corn oil) by intraperitoneal injection at 50 mg kg⁻¹ twice daily, 12 h apart, for 48 h. For sustained activation, MMTV-Cre Rosa26-LSL-CAG-MYC^ERT2−/+^ or MMTV-Cre Rosa26-LSL-CAG-MYC^ERT2-/-^ females received tamoxifen at 50 mg kg⁻¹ once daily by oral gavage for 13 days. Two hours before being killed, all mice received BrdU in saline (10 mg ml⁻¹) by intraperitoneal injection at 50 mg kg⁻¹. Mice were culled by cervical dislocation. The fourth inguinal fat pad was dissected, fixed in 10% NBF for 24 h and then paraffin-embedded. The remaining fat pads were snap-frozen in liquid nitrogen.

#### Orthotopic mammary tumour transplantation

Cells were seeded to be 80% confluent on the day of injection, trypsinised, washed twice with PBS, counted, and resuspended in ice-cold 1:1 (v/v) PBS and Matrigel (Corning, 11553620) at 75,000 cells per 50 µl. Recipient NSG females aged 6 to 8 weeks were anaesthetised with isoflurane (Zoetis, 50019100), the skin surrounding the nipple was wiped with ethanol, and 50 µl of cell suspension was injected into the fourth inguinal mammary fat pad. Mice were monitored for tumour formation, and once tumours were palpable they were measured twice weekly with callipers. Tumour volume was calculated as (length × width²)/2. Mice were culled when tumour size reached 1500 mm^3^. The primary tumour was divided, with one portion snap-frozen in liquid nitrogen and one portion fixed in 10% NBF for 24 h. The lungs were removed and fixed in 10% NBF for 24 h. For RNA-sequencing, seven orthotopic tumours per group were taken.

#### Experimental lung metastasis by intravenous injection

Cells were seeded to be 80% confluent on the day of injection, trypsinised, washed twice with PBS, counted, and resuspended in ice-cold PBS at 100,000 cells per 100 µl. Recipient NSG females aged 6 to 8 weeks were warmed in a heat chamber at 37 °C for 5-10 min. Once the tail vein was dilated, mice were restrained, the tail was wiped with ethanol and 100 µl of cell suspension was injected into the lateral vein. Lung colonisation was followed by bioluminescence imaging. At the endpoint, the lungs were removed and fixed in 10% NBF for 24 h at room temperature.

#### Bioluminescence imaging

Mice received 100 µl of D-luciferin (Revvity, 122799) in saline (30 mg ml⁻¹) by intraperitoneal injection and were anaesthetised with isoflurane (Zoetis, 50019100). Images were acquired 15 min after injection on an IVIS Spectrum (PerkinElmer) with the exposure set to automatic. Regions of interest were drawn around areas of signal and total flux, in photons per second, was extracted using Living Image software (Revvity).

#### Circulating tumour cells

Mice with orthotopic mammary tumours were anaesthetised once tumours reached the experimental endpoint, and 500 µl of blood was collected by cardiac puncture into EDTA-coated tubes. Erythrocytes were lysed in a red blood cell lysis buffer (170 mM Tris, 150 mM ammonium chloride, pH 7.4) and samples were analysed on a BD LSRFortessa. Blood from a tumour-free wild-type mouse was acquired in parallel and used to set the gate for tumour cell detection.

#### Histology and image quantification

Dissected tissue was fixed in 10% NBF for 24 h, transferred to 70% ethanol and embedded in paraffin. Sectioning and staining were performed by the Experimental Histopathology Science Technology Platform at the Francis Crick Institute. Sections were cut, dewaxed and subjected to citrate buffer antigen retrieval for 20 min at 95 °C. Slides were washed three times for 5 min in PBS and blocked for 2 h in 10% donkey serum in PBS with 0.1% Triton X-100. Sections were incubated overnight at 4 °C in a humidified chamber with primary antibodies diluted in the blocking buffer. Slides were washed three times for 5 min in PBS with 0.1% Triton X-100, incubated with secondary antibodies in a blocking buffer for 1 h at room temperature. Then they were washed twice for 5 min in PBS and once in distilled water, counterstained with DAPI and mounted. Antibodies are listed in Supplementary Table 1.

Slides were scanned on a PhenoImager HT 2.0 (Akoya Biosciences) and images were analysed in QuPath (version 0.5.1). Mammary epithelial cells were identified as cells positive for either GFP, YFP or E-cadherin depending on the strain used (described above), and orthotopic tumour cells as cells positive for luciferase or RFP. Cleaved caspase-3 positive and BrdU positive cells were quantified by positive cell detection and expressed as a percentage of the identified epithelial cells. For MYC, the mean nuclear signal intensity was extracted from the same GFP and E-cadherin positive cells. To quantify lung metastasis, four sections 200 µm apart were stained with haematoxylin and eosin and for a tumour cell marker, and metastatic burden was expressed as the area of metastasis per total lobe area.

### In vitro experiments

#### Cell lines and culture conditions

MYAZ cells (MYAZ12.3i)^23^ and immortalised mouse mammary epithelial cells (iMMECs), derived previously in our lab^21^. Primary cell medium was DMEM/F12 (Gibco, 21331020) supplemented with 10% fetal bovine serum (Gibco, 10500064), 10 mM HEPES (Gibco, 15630-056), 2 mM L-glutamine (Gibco, 25030-024), 5 µg ml⁻¹ insulin (Sigma, I1882), 1 µg ml⁻¹ hydrocortisone (Sigma, H0888), 10 ng ml⁻¹ mouse EGF (PeproTech, 315-09) and antibiotic-antimycotic (Gibco, 15240062). Cells were grown at 37 °C in 5% CO₂ in a humidified incubator (Heracell, ThermoFisher, 50145503) and were passaged with 0.25% trypsin-EDTA (Gibco, 25200056) at 85 to 95% confluency. HEK293T cells were obtained from and authenticated by the Cell Services Science Technology Platform at the Francis Crick Institute and were cultured in DMEM (Gibco,11965092) supplemented with 10% fetal bovine serum and antibiotic-antimycotic. All lines were tested for mycoplasma, either with the MycoAlert detection kit (Lonza, LT07-318) or by the Cell Services Science Technology Platform, and were confirmed negative throughout.

#### Plasmids and cloning

Plasmids obtained from Addgene or from other laboratories were transformed into Stbl3 competent bacteria (Invitrogen, C737303), single colonies were expanded overnight in 50 ml cultures under the appropriate antibiotic, and plasmid DNA was recovered by midiprep (Zymogen). All plasmids used are listed in Supplementary Table 2, with their sources and Addgene identifiers.

For overexpression constructs, the coding sequence of each gene was amplified from cDNA with primers adding an NheI site at the 5′ end and an EcoRV site at the 3′ end. The pLenti-RFP or pLenti-GFP empty vector was digested with NheI and EcoRV for 1 h at 37 °C, and the digested vector and PCR product were resolved on a 1% agarose gel and gel-purified (Monarch, T1120S) before ligation with Quick Ligase (NEB, M2200). Every plasmid was verified by full-plasmid nanopore sequencing before use.

For knockout cells, guide RNA sequences (Supplementary Table 3) were ordered as DNA oligonucleotides, resuspended in water at 100 µM, and phosphorylated and annealed at 37 °C for 30 min followed by 95 °C for 5 min and stepwise cooling to 25 °C at 5 °C min⁻¹. The pX330 vector was digested with BbsI (NEB, R0539S) for 30 min at 37 °C, gel-purified and ligated with the annealed oligonucleotides. Constructs were transfected into MYAZ cells (2 µg with Xtremegene HP). 48 hrs after transfection GFP positive cells were FACS sorted. Editing efficiency was sufficient to work with a polyclonal pool, so no single-cell clones were derived. Cells transfected with non-targeting guides were used as the matched control.

#### Virus production and generation of stable lines

One day before transfection, 5 × 10⁶ HEK293T cells were plated per 10 cm dish. For lentivirus, 8 µg of transfer plasmid was co-transfected with 6 µg psPAX2 (Addgene, 12260, a gift from Didier Trono) and 2 µg pMD2.G (Addgene, 12259, a gift from Didier Trono) using 32 µl of X-tremeGENE HP DNA transfection reagent (Roche, 6366236001). For retrovirus, 5 µg of transfer plasmid was co-transfected with 4.5 µg pUMVC (Addgene, 8449, a gift from Bob Weinberg) and 0.5 µg pCMV-VSV-G (Addgene, 8454, a gift from Bob Weinberg) using 20 µl of the same reagent.

Viral supernatant was harvested 48 h and 72 h after transfection and passed through a 0.45 µm filter. Pooled supernatants were incubated overnight at 4 °C on rollers with 10% (w/v) PEG-8000 and 0.3 M NaCl, and then the virus was pelleted at 1,600g for 1 h. Pellets were resuspended in one hundredth of the starting volume in PBS and stored at −80 °C in single-use aliquots.

Target cells were transduced with one viral aliquot in the presence of 8 µg ml⁻¹ polybrene for 24 h and allowed to recover for 24 h. Transduced cells were then selected with the appropriate antibiotic, or, for constructs carrying a fluorescent protein, sorted on a Sony SH800 cell sorter. Antibiotic selection was continued until no viable cells remained on a non-transduced control plate. Polyclonal populations were used throughout, and no single-cell clones were derived. Overexpression and knockdown were confirmed by immunoblotting and RT-qPCR.

Lines carrying two constructs (EV + EV, Bcl-xL + EV, Bcl-xL + Pgc-1α, EV + Ndi1 and Bcl-xL + Ndi1) were generated by sequential transduction and selection.

#### Doxycycline-inducible Myc

Conditional Myc lines were generated by transducing iMMECs or MYAZ cells with separate lentiviruses encoding the reverse tetracycline-controlled transactivator (rtTA) and c-Myc under the tetracycline response element (Tre-Myc), giving the iMMEC + Tre-Myc and MYAZ + Tre-Myc lines. A matched Tre-GFP line was generated in parallel and used as the induction control. Myc was induced with 500 ng ml⁻¹ doxycycline (Sigma, D9891), and control cultures received the equivalent volume of vehicle. Three induction regimes were used: For acute induction, doxycycline was applied for 48 h; For continuous induction, doxycycline was maintained for 14 days, with medium and doxycycline replaced every 48 hrs (cells remaining at the end of this period are referred to as the surviving population); For the passaged lines, cells were carried in standard medium for 7 days after selection before doxycycline was applied for 48 h.

The surviving fraction of Pgc-1α-expressing MYAZ cells analysed by RT-qPCR was the population remaining after 4 days.

#### Compound treatments in cultured cells

ABT-737 (Cayman Chemical, 11501) was applied at 5, 10, 15, 20 and 25 µM for 48 h, with dimethyl sulfoxide as the vehicle control. All other compounds were used only within the assays described below, at the concentrations given there.

### Assays

#### Measurement of apoptosis by flow cytometry

Cells were seeded and treated as described for each experiment. At the endpoint, the culture medium was collected so that detached cells were retained, the monolayer was washed once with PBS and the wash was collected with it. Cells were then trypsinised, combined with the collected medium and wash, and pelleted at 400g for 5 min. Pellets were resuspended in 200 µl of annexin-binding buffer containing 5 µl of annexin V together with one membrane-impermeant viability dye, either propidium iodide, Draq7 or Sytox Green, chosen in each experiment so as to avoid spectral overlap with the fluorescent proteins carried by the lines. Samples were incubated for 15 mins at room temp and acquired on a BD LSRFortessa.

Cells were gated on forward scatter height against side scatter height, doublets were excluded by gating forward scatter height against forward scatter area, and live cells were defined as negative for both annexin V and the viability dye. Dead and Apoptotic cells were defined as the cells positive or either Annexin V, viability dye or positive for both. Every experiment included unstained and single-colour compensation controls. Analysis was performed in FlowJo (BD Biosciences)

#### Proliferation

Cells were seeded at 5 to 10% confluency in the plate format appropriate to the experiment and allowed to attach overnight. Medium was then exchanged for the experimental condition and plates were imaged every 4 h on an Incucyte live-cell imaging system (Sartorius). Proliferation was expressed as the percentage confluency of the imaged field over time, calculated by the Incucyte software.

#### High-resolution respirometry

Cells were seeded in 10 cm dishes to reach 80 to 90% confluency on the day of the assay. Respiration was measured at 37 °C in an Oxygraph-2k with a 2 ml chamber (O2k, Oroboros Instruments), air-calibrated on the day of use, with every sample run in two chambers. Cells were trypsinised and 2 - 4 × 10⁶ cells were resuspended in respiration medium, consisting of phenol-free DMEM/F12 (Gibco, 21041025) with 10% fetal bovine serum, 10 mM HEPES and antibiotic-antimycotic at 1×, and added to the chamber.

Routine respiration was recorded first. Oligomycin was then added (0.5-2 µM, optimised per cell line) to give the leak rate, followed by stepwise titration of FCCP to 1-3.5 µM to give the maximal uncoupled rate, and finally rotenone (0.5 µM) with antimycin A (2.5 µM) to give residual oxygen consumption. Residual oxygen consumption was subtracted from all rates before analysis, and rates were normalised to cell number. Data was recorded and exported in DatLab (Oroboros Instruments). ATP-linked respiration was calculated as the difference between the basal and leak respiration.

#### Live-cell imaging

For all imaging experiments cells were seeded on glass-bottom FluoroDishes (VWR, 734-2904) so as to be 60 to 70% confluent at the time of imaging. Before each experiment the medium was exchanged for a recording medium (10 mM HEPES buffered phenol-free DMEM/F12). Imaging was performed at 37 °C on an LSM 880 confocal microscope with Airyscan (Carl Zeiss), using a plan-Apochromat 63x/1.4 oil DIC objective and ZEN software (Carl Zeiss). Regions of interest were drawn around individual cells and mean fluorescence intensity was extracted per cell, so that the unit of measurement within an experiment is the cell and the unit of replication is the biological replicate.

#### Mitochondrial membrane potential

Mitochondrial membrane potential was measured with tetramethylrhodamine methyl ester (TMRM, Invitrogen, T668), which distributes across the inner membrane according to the Nernst equation. Cells were washed with PBS and incubated in recording medium containing 25 nM TMRM with 10 µM verapamil, added to inhibit multidrug-resistance transporter-mediated dye efflux, for 35 to 50 min at 37 °C until the dye had equilibrated; the exact loading time was set for each line. TMRM was imaged with the DPSS laser source (λex = 561 nm, λem = 575–625 nm) at 37 °C, with the laser power set to 0.02%. The mitochondrial signal was isolated by Otsu thresholding, and mean mitochondrial intensity was extracted per cell.

The low dye concentration places the measurement in distribution rather than quench mode, so intensity rises with hyperpolarisation. This was confirmed in each line by time-lapse acquisition in which oligomycin was added first, to test the direction of operation of the ATP synthase, followed by FCCP at 5 µM, which collapsed the signal in every case.

#### Mitochondrial NAD(P)H redox state

The redox state of the mitochondrial NAD(P)H pool was measured from intrinsic autofluorescence by calibrating the basal signal between its fully reduced and fully oxidised limits in the same cell. Cells were washed with PBS and transferred to the recording medium and imaged using the Carl Zeiss LSM 880 confocal microscope equipped with an ultraviolet (UV) laser (λ_ex_ = 355 nm, λ_em_ = 410–480 nm) and quartz Plan-Apochromat 63x /1.4 oil objective at 37 °C. Images were acquired from a single z-plane with the pinhole wide open to maximise signal and laser illumination intensity kept to a minimum (0.1-0.2%) to avoid phototoxicity.

After acquiring baseline images, cells were first exposed to 2.5 μM FCCP to depolarise the mitochondria completely and achieve maximal respiration. The oxidation of the mitochondrial pool of NADH into non-fluorescent NAD+ led to the lowest fluorescence signal, which was considered as 0%. Thereafter, 1 mM cyanide (NaCN), an inhibitor of mitochondrial respiration, was added to allow the regeneration of the mitochondrial pool of NADH (the highest fluorescence signal was considered 100%). The baseline autofluorescence acquired from each cell was normalised between the minimal (0%) and maximal (100%) fluorescent signals to calculate the redox index.

#### Cytosolic ATP:ADP ratio

Cells were transduced with 200 µl of concentrated PercevalHR lentivirus in the presence of 8 µg ml⁻¹ polybrene, and the medium was exchanged after 24 h. For imaging, cells were washed with dPBS and transferred to the recording medium. PercevalHR was imaged with sequential excitation with a 405 diode laser and with an argon laser (λ_ex1_ = 405 nm, λ_ex2_ = 488nm), and emission (λ_em_ = 510-530 nm) with a main beam splitter 405/488. Mean intensity at each excitation wavelength was extracted per cell, and the ATP:ADP ratio was expressed as the ratio of the ATP-bound (488nm excitation) to the ADP-bound (405 nm excitation) signal.

### Molecular biology

#### RNA extraction and RT-qPCR

Total RNA was extracted from cultured cells with the RNeasy Mini Kit (Qiagen, 74104) and from mammary tissue and tumours with the RNeasy Lipid Tissue Mini Kit (Qiagen, 74804), in each case according to the manufacturer’s instructions, including on-column DNase digestion. RNA concentration and purity were assessed by ultraviolet absorbance (NanoDrop, ThermoFisher). Complementary DNA was synthesised from 2 μg of total RNA with the High-Capacity cDNA Reverse Transcription Kit (Applied Biosystems, 4368814), using random primers, at 37 °C for 60 min followed by heat inactivation at 95 °C. Quantitative PCR was performed in 10 µl reactions loaded in technical triplicate into 384-well optical plates (ThermoFisher, 4343814), each containing 20-50 ng of cDNA, 5 µl of Power SYBR Green PCR Master Mix (ThermoFisher, 4367659), 5 pmol of each primer and nuclease-free water to volume. Plates were sealed, mixed and centrifuged briefly, and run on a ViiA 7 Real-Time PCR System (ThermoFisher) with 10 min at 95 °C followed by 40 cycles of 15 s at 95 °C and 60 s at 60 °C. Amplification was detected through the increase in fluorescence of SYBR Green on binding double-stranded DNA, and a melt curve was acquired in 0.2 °C increments at the end of every run to confirm a single product. Relative expression was calculated by the 2^−ΔΔCt method^38^, normalised to Hprt1 or Actb and expressed relative to the control condition of each experiment. Primer sequences are listed in Supplementary Table 3.

#### RNA sequencing

For mammary epithelial cells mammary fat pads were collected from MMTV-Myc+ females and MMTV-Myc− littermates at the ages indicated in the figures, and epithelial cells were isolated by collagenase digestion as described above. Total RNA was extracted with the RNeasy Lipid Tissue Mini Kit (Qiagen, 74804) and quantified by ultraviolet absorbance. Libraries were prepared with the Watchmaker RNA Library Prep Kit with Ribo+ depletion (Watchmaker Genomics). Paired-end sequencing was then performed on the NovaSeq 6000 (Illumina) with a read length of 100 bp and a minimum read count of 25 million per sample by the Advanced Sequencing Facility at the Francis Crick Institute.

Orthotopic tumours were collected at the end point (1.5 cm), RNA was extracted as above. The RNA samples were quantified fluorometrically using the Invitrogen Qubit RNA Assay and assessed for RNA quality and integrity using the Agilent Fragment Analyzer 5300. Poly A mRNA was isolated from the total RNA using the NEBNext® Poly(A) mRNA Magnetic Isolation Module (E7490L; New England Biolabs, USA), according to the manufacturers’ instructions. Following Poly A isolation, the mRNA was purified using Agencourt® RNAClean® XP Beads (Beckman Coulter, Inc., USA; #A63987). Strand-specific RNA-seq libraries were then prepared using the NEBNext Ultra II Directional RNA Library Prep Kit for Illumina and NEBNext Multiplex Oligos for Illumina, according to the manufacturer’s instructions. The prepared libraries were purified using Agencourt AMPure XP magnetic beads (Beckman Coulter Life Sciences, USA). Library concentrations were quantified using the Promega QuantiFluor® dsDNA Assay, and fragment size distributions were assessed using the Agilent TapeStation 4200 system. Library molarity was calculated based on the measured concentrations and fragment sizes. All libraries were normalised to the same concentration and pooled for sequencing. Paired-end sequencing to 25M Reads per sample (2 × 150 bp) was performed on an Illumina NovaSeq X system using a 25B flow cell. Library preparation and sequencing were performed by Source BioScience (Cambridge, UK).

#### Protein extraction and immunoblotting

For cultured cells, plates were placed on ice, washed with ice-cold dPBS, and cells were scraped into 100 µl of ice-cold RIPA buffer (ThermoFisher, 89900) supplemented with Halt protease and phosphatase inhibitor cocktail (ThermoFisher, 78440). For tissue, 3 mg of material ground to a powder under liquid nitrogen was taken into 300 µl of the same buffer. Lysates were vortexed at maximum speed, held on ice for 10 min, sonicated for 8 min in a water bath at 4 °C to shear DNA, and cleared at 18,000g for 20 min at 4 °C, and the supernatant was retained.

Protein concentration was determined with the Pierce BCA assay (ThermoFisher, 23225), in which peptide bonds reduce Cu²+ to Cu+ in alkaline conditions and bicinchoninic acid chelates Cu+ to form a complex absorbing at 562 nm. Then 2 µl of lysate or of bovine serum albumin standard was combined in triplicate with 200 µl of working reagent, incubated in the dark for 20 min, and read at 562 nm on a CLARIOstar PLUS plate reader (BMG Labtech), with concentrations interpolated from the standard curve. Lysates were then diluted to 1.2 µg µl⁻¹ in 4× Laemmli sample buffer (Bio-Rad, 1610747) containing 10% 2-mercaptoethanol (Bio-Rad, 1610710). Samples were heated to 55 °C for 10 min, and 20 µg of protein was loaded per lane on NuPAGE 4 to 12% Bis-Tris gels (ThermoFisher, NP0323) and separated at 120 V for 2 h. Proteins were transferred to methanol-activated PVDF membranes (Immobilon-FL, IPFL00010) by semi-dry transfer at 2.5 A and up to 25 V for 10 min on a Trans-Blot Turbo system (Bio-Rad, 1704150). Membranes were blocked in 5% bovine serum albumin in Tris-buffered saline with 0.1% Tween 20 (TBST) for 1 h at room temperature, then incubated with primary antibodies diluted in the same buffer, either for 1 h at room temperature or overnight at 4 °C. Membranes were washed three times for 5 min in TBST, incubated for 1 h at room temperature with IRDye 680 or IRDye 800 conjugated secondary antibodies (LI-COR, 926-32210), washed again three times for 5 min, and imaged on an Odyssey DLx (LI-COR). Because detection is by direct infrared fluorescence rather than enzymatic chemiluminescence, the signal is linear over a wide range and is suited to quantification. Where blots were quantified, images were analysed in Image Studio (LI-COR), band intensity was normalised to the loading control on the same membrane, and values were expressed relative to the control condition. Antibodies, their suppliers, catalogue numbers, RRIDs and working dilutions are listed in Supplementary Table 1.

### Computational and statistical analysis

#### RNA-seq processing and differential expression

Reads from purified mammary epithelial cells (MECs) were processed by the Bioinformatics & Biostatistics Science Technology Platform at the Francis Crick Institute with nf-core/rnaseq v3.3^39^, using its STAR and RSEM option. Reads were aligned to the GRCm38 assembly (Ensembl release 95 annotation) with STAR v2.7.6a^40^, and gene-level counts were estimated with RSEM v1.3.3^41^. Reads from the orthotopic tumours were processed by Source BioScience (Cambridge, UK) with nf-core/rnaseq v3.22.2, in which they were trimmed with Trim Galore v0.6.10 and aligned to the GRCm39 primary assembly (Ensembl release 115 annotation) with STAR v2.7.11b. Gene-level counts were then estimated from these alignments with Salmon v1.10.3^42^ and summarised with tximport^43^. In both datasets, the estimated counts were rounded to integers before they were passed to DESeq2. The 24 MEC samples (six mice per age and genotype) were analysed with DESeq2^44^ under the design ∼ age × genotype, retaining genes with at least 10 counts in at least four samples. Wald tests were applied to Myc+ versus WT at each age, to 12W versus 6W in each genotype and to their interaction. Log2 fold changes were left unshrunken, and *P* values were adjusted by independent hypothesis weighting (IHW)^45^ with the mean normalised count as covariate. Size-factor-normalised counts and variance-stabilised expression (blind = FALSE) were taken from the same model. Ensembl gene identifiers were mapped to MGI symbols and to human orthologues through an Ensembl BioMart query of genes with a one-to-one or one-to-many human orthologue (February 2026); the cached table is deposited with the code. Genes outside it (4,400 of the 18,523 tested in the MEC data) entered no symbol-based analysis; three OXPHOS subunits are among them (*Atp5mc1*, *Atp5mg* and *Cox7b*).

#### Gene sets, set scores and pathway priority

Gene sets were taken from a library assembled for this study (mammary_geneset_library v1.0.1, deposited with its build scripts and the provenance of every input https://github.com/gszabadkai/mammary_geneset_library; https://doi.org/10.5281/zenodo.24608994; 986 sets in nine categories). It combines the MitoCarta3.0 MitoPathways^46^ with published and curated signatures of MYC activity, mammary development, metabolism, proliferation, transcription factor targets (published lists and ChIP-Atlas^47^ tables as of June 2026) and apoptosis, and with sets derived from their intersections. The source of each set, its mapping from human to mouse orthologues and its designation for enrichment testing or per-sample scoring are recorded in a provenance table deposited with the code. Enrichment was tested with fgsea^48^, using the multilevel method (eps = 0, sets of 10 to 500 genes) on the DESeq2 Wald statistic of each contrast, separately for each library category and for the 50 MSigDB Hallmark sets^49^. The Hallmark sets were those of release 2026.1.Hs, mapped to mouse orthologues with msigdbr 26.1.0. Duplicate gene symbols were collapsed to the largest absolute statistic, and *P* values were adjusted by the Benjamini–Hochberg method within category.

For the principal component analysis, each library set designated for per-sample scoring and with at least five expressed genes was scored per mouse as the mean of the z-scored variance-stabilised expression of its genes (885 sets). The centred, unscaled score matrix was decomposed, and the loading of a set was its correlation with the first component. Mitochondrial content was estimated per mouse as the fraction of nuclear-encoded raw counts carried by each of four mitochondrial gene sets, and genotype was tested in a linear model of the log2 fraction on age and genotype.

Mitochondrial pathway priority scores (mitoPPS) were computed as described^15^ from DESeq2 size-factor-normalised counts on the linear scale. In each sample, every MitoCarta3.0 MitoPathway was summarised as the mean of its genes and its ratio to every other pathway was taken. Each ratio was divided by its mean across the samples of the dataset, and the mitoPPS of a pathway was the mean of its corrected ratios. The scores are therefore relative to the samples scored together, and each dataset was scored separately. Two modifications were made to the MitoPathway annotation: (i) the 13 mtDNA-encoded genes were moved into one separate pathway, leaving all other pathways nuclear-encoded, and (ii) for the MEC dataset, pro-apoptotic and anti-apoptotic subgroups were added under Apoptosis. Pathways with fewer than three expressed genes were not scored, which left 143 nuclear MitoPathways across the three levels of the MitoCarta3.0 hierarchy. Groups were compared by two-sided Welch’s t-test on per-mouse scores, with Benjamini–Hochberg adjustment across MitoPathways within each contrast. The expression change of a MitoPathway was the mean unshrunken log2 fold change of its genes, and its priority change was the difference between group means of mitoPPS. Across MitoPathways, changes were related by Pearson correlation or least-squares regression, with the mtDNA pathway excluded.

#### Tests against matched random gene sets

The change of a gene set between 6W and 12W was the mean unshrunken log2 fold change of its genes within each genotype. It was compared with 2,000 random gene sets, in which each gene of the set was replaced by a gene drawn with replacement from the same expression bin (20 equal-sized bins of mean normalised count). A set was marked as changed (two-sided empirical *P* < 0.05) when its value lay at or beyond the 2.5th or 97.5th percentile of the random sets. The difference between OXPHOS subunits and proliferation in WT glands was compared with 2,000 paired draws of matched sets, and its one-sided empirical *P* value was the fraction of random differences at or below the observed one.

#### Attenuation of the Myc effect and Bcl-2 family ratios

The overall attenuation of the Myc effect was the slope of a least-squares fit through the origin of the 12W on the 6W Myc+ versus WT log2 fold change. The fit used the genes changed by Myc at 6W, defined by an IHW-adjusted *P* < 0.1, an absolute log2 fold change of at least 0.2 and a mean normalised count of at least 20. The distance of a gene from this attenuation line (z) was its 12W log2 fold change minus the slope times its 6W log2 fold change, divided by the standard error of that difference. This standard error combined the DESeq2 standard errors of the two log2 fold changes as √(SE12W² + slope² × SE6W²), with the slope treated as fixed. The two-sided empirical *P* value of a gene was the fraction of genes with an equal or larger absolute distance, among all genes passing the same fold-change and expression thresholds at 6W.

Expression ratios of nine pro-apoptotic to anti-apoptotic Bcl-2 family gene pairs were calculated per mouse from log2(normalised count + 1), and each was fitted by a linear model on age × genotype. The Myc effect at 6W was tested by two-sided t-test, without adjustment across ratios. The 12W effects were compared with the 6W effects multiplied by the slope of a fit through the origin over the eight ratios other than *Bbc3:Bcl2l1*. The coupling of the *Bbc3:Bcl2l1* ratio to OXPHOS priority was tested in a linear model of the z-scored ratio on genotype × z-scored OXPHOS-subunit mitoPPS. Composite scores of epithelial (*Epcam, Krt8, Krt18, Krt5, Krt14, Krt17 and Cdh1*) and immune (*Ptprc, Cd52, Cd3e, Cd74, Itgam* and *Ms4a1*) marker genes were included as covariates, each as the mean z-score of log2(normalised count + 1). The interaction was tested by two-sided t-test and against 5,000 permutations of OXPHOS priority within each age. The permutation *P* value was one-sided, the fraction of permutations giving an interaction at least as large as the observed one.

#### Orthotopic tumour RNA-seq

All transcript measurements in orthotopic tumours (Fig. 3g–i and Extended Data Fig. 5d) come from one RNA-seq dataset, with seven randomly selected tumours per group. The analyses used 49 tumours of two series: (i) a vector series carrying EV + EV, Bcl-xL + EV or Bcl-xL + Pgc-1α, and (ii) a CRISPR series of non-targeted or *p19arf*-knockout cells carrying EV or Pgc-1α. *Ppargc1a* and *Cdkn2a* expression is given as counts per million of the Salmon gene counts, without further modelling. OXPHOS-subunit mitoPPS was computed per tumour from size-factor-normalised counts of the 49 tumours, and each arm was compared with its matched control, the same background without the transgene, as the difference of group medians. The interval of that difference is the 2.5th to 97.5th percentile of 5,000 bootstrap resamples, in which tumours were resampled with replacement within each group.

For Extended Data Fig. 5d, the 21 tumours of the vector series were fitted with DESeq2 under the design ∼ arm, retaining genes with at least 10 counts in at least two tumours. Bcl-xL + Pgc-1α was contrasted with each control by Wald test with IHW adjustment. Variance-stabilised expression (blind = FALSE) was z-scored per gene across the 21 tumours and averaged per arm, and the 22-gene signature was tested as a set by fgsea on the Wald statistic.

#### Human cohorts: Data and scores

TCGA-BRCA gene counts (GDC STAR counts, GENCODE v36) were obtained through the UCSC Xena GDC hub^9^ and converted from log2(count + 1) to integer counts. Columns that averaged replicate aliquots were excluded, and primary tumours were retained (*n* = 1,095). SCAN-B counts (GSE202203, *n* = 3,207)^10^ were rounded to integers. In both cohorts, DESeq2 size factors gave normalised counts on the linear scale, and a blind variance-stabilising transformation gave log-scale expression. Analyses used the tumours with complete covariates, namely PAM50 subtype, ABSOLUTE tumour purity and leukocyte fraction in TCGA-BRCA (*n* = 938) and PAM50 subtype in SCAN-B (*n* = 3,143). The three neoadjuvant chemotherapy cohorts^11–14^ and METABRIC^37^ were analysed on the log scale as deposited. In every cohort, gene-set symbols absent from the expression matrix were matched to superseded symbols through the MitoCarta3.0 synonyms (the CollecTRI regulon excepted), and the number of genes scored for the OXPHOS, reference MYC and proliferation sets is given in Supplementary Table 4. OXPHOS level was the GSVA score^50^ of the 89 nuclear-encoded OXPHOS subunits of MitoCarta3.0 (Gaussian kernel, log-scale expression), and OXPHOS priority was the mitoPPS of the same set. Priority requires counts on the linear scale and was therefore computed in TCGA-BRCA and SCAN-B only. Proliferation was the GSVA score of the MSigDB Hallmark E2F targets and G2M checkpoint sets combined (release 2026.1.Hs), without the genes of the reference MYC signature (318 genes). The reference MYC activity score was the GSVA score of an integrated mouse and human MYC signature^51^. Three comparator MYC activity scores were also computed: (i) the MYC_UP.V1_UP signature^52^ and (ii) the Hallmark MYC targets V1 set (MSigDB), both by GSVA, and (iii) the CollecTRI MYC regulon^53^ (retrieved through OmniPath on 28 August 2026 and deposited with the code), scored with the univariate linear model of decoupleR^54^. MitoCarta3.0 genes were removed from all four MYC gene sets, which left 61 genes in the reference signature. All scores were computed within cohort and were never pooled across cohorts.

#### BCL-2 family models

Twelve BH3-only and anti-apoptotic BCL-2 family genes were analysed in TCGA-BRCA and SCAN-B, together with the effectors *BAX, BAK1* and *BOK*. The log2(normalised count + 1) of each gene, all scores, tumour purity and leukocyte fraction were converted to normal scores within cohort (Blom transformation). Each gene was then fitted by ordinary least squares on OXPHOS, MYC activity and proliferation together, adjusted for PAM50 subtype and, in TCGA-BRCA, for tumour purity and leukocyte fraction. Coefficients are thus in standard deviations per standard deviation, and their 95% confidence intervals are t-based. The signature comprised the six MitoCarta3.0 members of the twelve whose partial Spearman correlation with OXPHOS level at fixed proliferation, averaged over the two cohorts, was at least 0.20 in absolute value. It was scored as the mean of the six within-cohort z-scores of log2 expression, with *MCL1* entering negatively, and then converted to a normal score. Its association with OXPHOS is descriptive, since that association defined the signature. The effectors were fitted for comparison and were not candidates for the signature.

For Fig. 4f, the difference between the *BBC3* and *BCL2L1* normal scores and OXPHOS priority were each residualised on MYC activity, proliferation and the covariates, and the slope between the residuals was tested by two-sided t-test. The difference between the OXPHOS coefficients of *BCL2L1* and *BBC3* (Extended Data Fig. 6b) was given a percentile interval from 2,000 bootstrap resamples of tumours, with both gene models refitted on each resample. For Extended Data Fig. 6d, tumours were divided at the within-cohort medians of the reference MYC score and of the OXPHOS score (medians over 1,040 TCGA-BRCA tumours with a copy-number call and all 3,207 SCAN-B tumours), and adjusted group means were estimated in linear models with the same covariates. Unadjusted associations among scores and between genes and scores are Spearman correlations within each cohort (Extended Data Fig. 6a,c).

#### Copy number, treatment response and survival

Co-occurrence of copy-number changes was analysed in 1,043 TCGA-BRCA primary tumours with ISAR-corrected GISTIC2 thresholded calls^55^ of the PanCanAtlas^56^. *BCL2L1* gain (GISTIC call of at least +1) and *MCL1* amplification (+2) were each regressed on *MYC* amplification (+2) by logistic regression, adjusted for aneuploidy score or, alternatively, for fraction genome altered. The models adjusted for aneuploidy score were repeated within each PAM50 subtype.

Pathological complete response (pCR) was modelled in each neoadjuvant cohort by logistic regression on the OXPHOS score, without and with the proliferation score, adjusted for receptor subtype and treatment arm wherever these varied within the cohort. Scores were standardised within the cohort, so that odds ratios are per standard deviation. Cohort estimates were pooled by inverse-variance meta-analysis, as a fixed-effect estimate where I² was below 50% and with the DerSimonian–Laird random-effects estimator^57^ otherwise; heterogeneity is given as I². In METABRIC, breast-cancer-specific death was modelled by Cox proportional-hazards regression on both standardised scores, adjusted for PAM50 subtype and treatment, in all patients and by oestrogen receptor status (immunohistochemistry, or expression as a second definition). The contrast between proliferation and OXPHOS was estimated within each model as the difference of the two log coefficients, with its variance from the model covariance matrix, and is reported as a ratio of odds or hazard ratios. The pooled contrast is the meta-analysis of the per-cohort contrasts, not the difference between two separately pooled estimates.

### Statistics and reproducibility

No statistical method was used to predetermine sample size, and group sizes were chosen on the basis of previous experience with these models. For experiments using transgenic mice, littermate controls were used throughout to avoid litter effects. For transplantation experiments, each cage held mice bearing a mixture of genotypes or constructs, to avoid cage effects. Mice were allocated to experimental groups randomly. No animals or data points were excluded from the experimental analyses. Exclusions from the public cohorts are stated in the Methods and in Supplementary Table 4. Statistical analyses were performed in GraphPad Prism (GraphPad Software, version 11) on at least three biological replicates. The statistical test used, the number of biological replicates and the number of mice are given in each figure legend, and each data point represents one biological replicate or one mouse as stated there.

Computational analyses were run in R and are reproduced in the deposited environment (R 4.6.1 and Bioconductor 3.23, with DESeq2 1.52.0, IHW 1.40.0, fgsea 1.38.0, GSVA 2.6.15, decoupleR 2.17.0 and survival 3.8-9), which is recorded in a lockfile and a container definition. Gene-level *P* values were adjusted by IHW, and *P* values across MitoPathways or gene sets by the Benjamini–Hochberg method, as stated in the legends. Random gene sets, permutations and bootstrap resamples were drawn under fixed seeds, which are carried in the deposited code. The multilevel estimation of fgsea is also stochastic and was seeded, since across ten repeated runs the normalised enrichment score of a set varied with a median standard deviation of 0.02 and by up to 0.24. The deposited data, code and seeds reproduce the values of every computed panel to within numerical precision. An independent rebuild of the environment from the lockfile in a Linux container reproduced every plotted value to within 1e-8 and every code-drawn panel pixel for pixel. The BCL-2 family models of the human cohorts were exploratory and post hoc, and their confidence intervals are not adjusted for multiplicity across genes.

## Data and code availability

The RNA-sequencing data generated in this study, comprising purified mammary epithelial cells of MMTV-Myc and wild-type mice together with orthotopic MYAZ tumours, are being deposited in the NCBI Gene Expression Omnibus. Access for editors and referees will be provided through a reviewer token during peer review, and the accession codes will be released on publication. The human data analysed here were obtained from TCGA-BRCA^9^, PanCanAtlas^56^, SCAN-B^10^, METABRIC^37^ and three neoadjuvant chemotherapy cohorts^11–14^, each available from its original source under the accession codes and access conditions given in Supplementary Table 4. Source data for the graphs in the main and Extended Data figures are provided with the paper, and all other data supporting the findings of this study are available within the Letter and its Supplementary Information.

The code that reproduces every computational analysis and panel of this study from the gene-count matrices and the deposited expression data is available at https://github.com/gszabadkai/myc_oxphos_paper and archived at Zenodo (https://doi.org/10.5281/zenodo.24609229). The repository holds the gene-set files, the per-patient METABRIC table behind Fig. 4i for readers without access to the cohort, the lockfile of package versions and a container definition. The open cohort data are downloaded by the code and verified against recorded checksums. The code is released under the MIT licence, and the files under data/ keep the terms of their sources, stated file by file. The gene-set library, with its build scripts and the provenance of every input, is deposited separately (mammary_geneset_library v1.0.1, https://github.com/gszabadkai/mammary_geneset_library; https://doi.org/10.5281/zenodo.24608994).

## Use of large language models

Claude (Anthropic), used through Claude Code and the Claude application (Opus models, May to November 2026), assisted in writing and revising the R code of the computational analyses, in assembling that code into the deposited repository, and in checking that the repository reproduces every computed panel. It also assisted in drafting the computational Methods and in checking them against the code. The authors specified the analyses, examined their results, and verified them by rerunning the deposited code and comparing its output with every computed panel, as described under Statistics and reproducibility. No data or images were generated by a generative AI tool. The authors take full responsibility for the content of the article.

## Reagent tables

Plasmids with sources and Addgene identifiers; antibodies with supplier; qPCR primer sequences; guide RNA sequences (Supplementary Tables 1-3)

## Materials availability

MYAZ cells, the iMMECs and every stable line reported here were generated in house, and available upon request.

## Acknowledgements

We thank Saidu Sesay, Ryan Layne-Mensah, Francesca Burrows and the whole Biological Research Facility (BRF), the Advanced Sequencing Facility (ASF), the Flow Cytometry Facility, the experimental Histopathology Facility (EHP) and the Viral Vector Core at the Francis Crick Institute for expert support, the members of the GS, MY labs for the insightful discussions. This work was supported by the Francis Crick Institute, which receives its core funding from Cancer Research UK, the UK Medical Research Council and the Wellcome Trust, FC001223 (M.Y.), AIRC (Associazione Italiana per la Ricerca sul Cancro, IG 13447 and 22221), Wellcome Trust Pathfinder Award (204458/Z/16/Z), Biotechnology and Biological Sciences Research Council (BB/L020874/1 and BB/P018726/1) and CRUK Pioneer Award (29264) (G.S). M.Y and G.S were supported by CRUK Grand Challenge Award 2015 C57633/A25043.

## Figures and Legends

(grouped by Main Figures, with associated Extended Data Figures

---

**Extended Data Figure 1.**
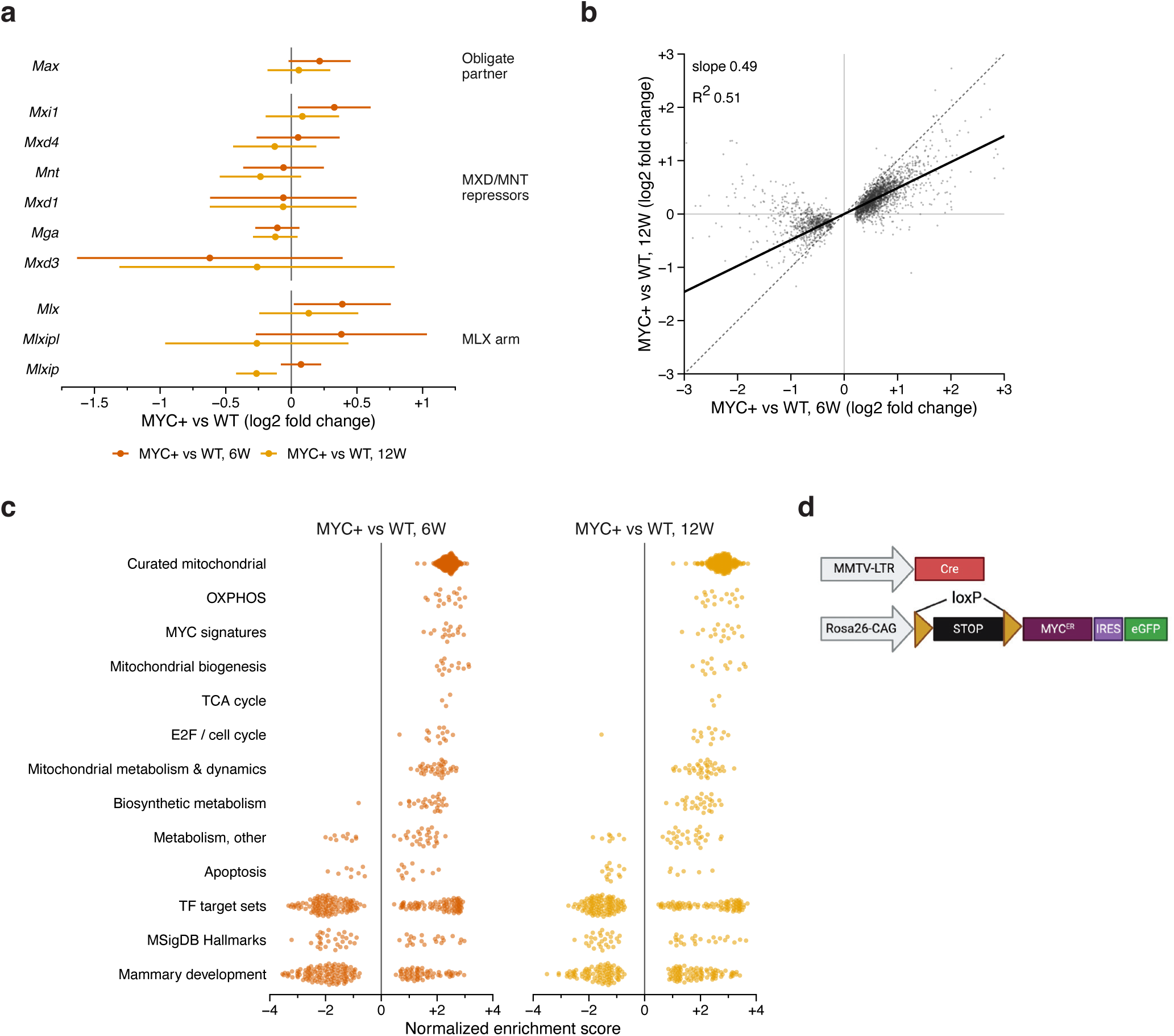
**a**, Expression of the Myc/Max/Mxd network genes, in Myc+ versus WT MECs at 6W and 12W: log₂ fold change with 95% confidence interval (DESeq2 Wald test; *n* = 6 mice per group). No comparison reached *P* < 0.05 (independent hypothesis weighting-adjusted) **b**, Myc+ versus WT log₂ fold change at 12W against 6W for the 2,648 genes changed by Myc at 6W (IHW-adjusted *P* < 0.1, |log₂ fold change| ≥ 0.2, mean normalised count ≥ 20); solid line, least-squares fit through the origin; dashed line, equal effect at both ages; R², squared Pearson correlation (*n* = 6 mice per group). **c**, Normalised enrichment scores of 866 gene sets (816 from the custom gene-set library (see Methods) and 50 MSigDB Hallmarks) for Myc+ versus WT at 6W (left) and 12W (right), from fGSEA on the DESeq2 Wald statistic; one point per gene set, grouped by programme (*n* = 6 mice per group). **d**, The MEC-specific inducible Myc model: MMTV-Cre and Rosa26-CAG-LSL-Myc-ER-IRES-eGFP (MycER) transgenes.

**Extended Data Figure 2.**
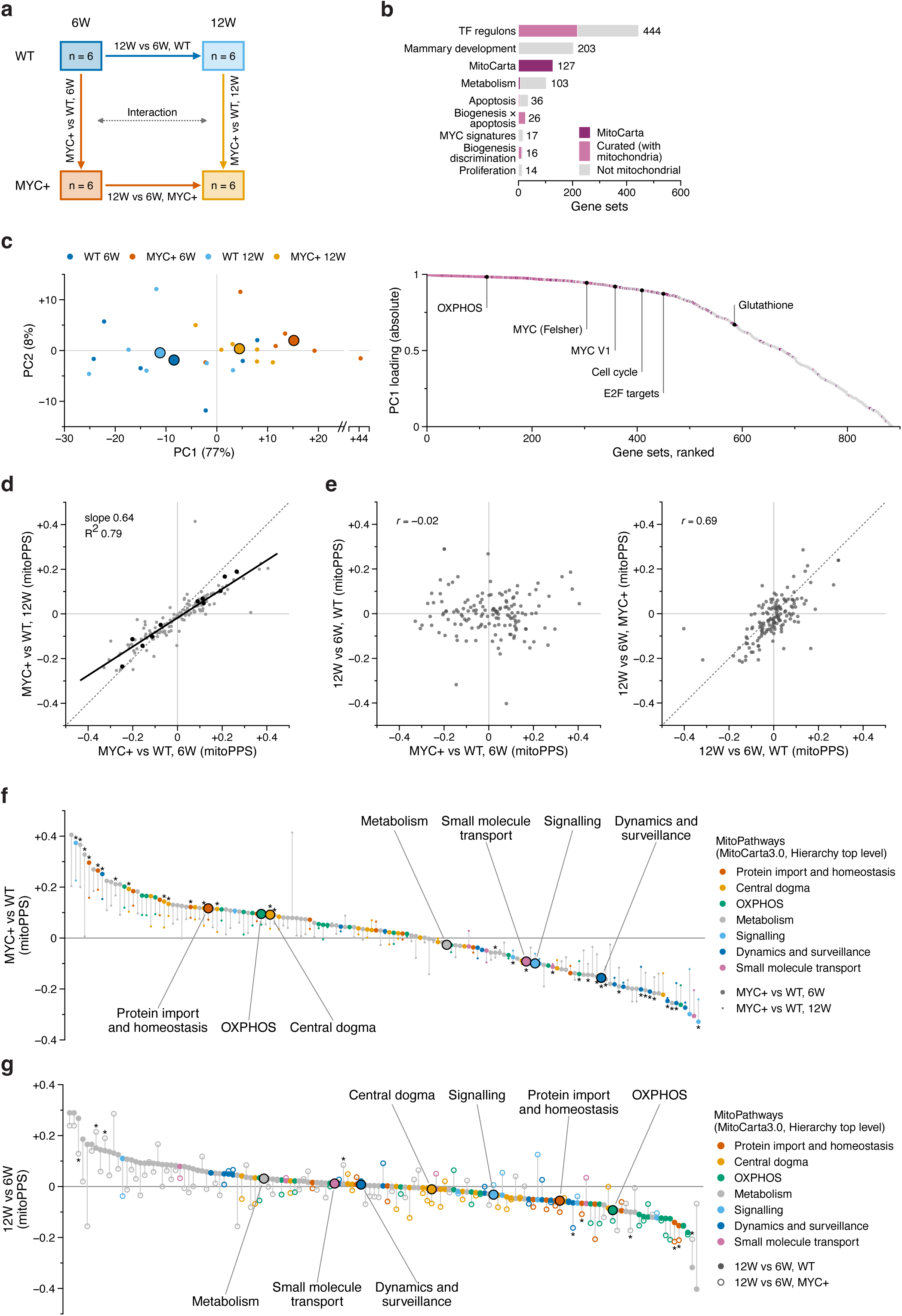
**a**, Design of the RNA-seq of purified MECs: WT and Myc+ mice at 6W and 12W (*n* = 6 mice per group); arrows, the contrasts of the DESeq2 model (age × genotype): Myc+ versus WT at each age, 12W versus 6W in each genotype, and their interaction. **b**, The gene-set library: number of gene sets per category (986 sets), coloured by mitochondrial content (MitoCarta3.0 sets; curated sets intersected with MitoCarta3.0; sets without this restriction). **c**, Principal component analysis of per-mouse gene-set scores (mean z-scored expression of each set’s genes; 885 sets). Left, PC1 against PC2 (variance explained in parentheses); small dots, mice; large dots, group means. Right, absolute PC1 loading (correlation of each set’s score with PC1) of the 885 sets, ranked and coloured as in **b**; selected sets are named. **d**, Myc+ versus WT priority (mitoPPS) at 12W against 6W for 143 nuclear MitoPathways; solid line, least-squares fit; dashed line, equal effect at both ages; black, the MitoPathways shown in Fig. 1e. **e**, Change in priority (mitoPPS) of 143 nuclear MitoPathways: WT 12W versus 6W against Myc+ versus WT at 6W (left), and Myc+ against WT of 12W versus 6W (right); dashed line, equal change; *r*, Pearson correlation. **f**, The 143 nuclear MitoPathways ranked by the Myc+ versus WT change in priority (mitoPPS) at 6W (large dots), each joined to the 12W change (small dots). Colour, top-level MitoPathway of the MitoCarta3.0 hierarchy; circled and named are the seven top-level MitoPathways. Asterisks, Benjamini–Hochberg-adjusted *P* < 0.05 at 6W (two-sided Welch’s t-test on per-mouse scores, adjusted across MitoPathways). **g**, As in **f**, ranked by the WT change in priority from 6W to 12W (filled dots), each joined to the Myc+ change (open dots); asterisks, adjusted *P* < 0.05; no WT change reached it. In **d–g**, *n* = 6 mice per group.

**Extended Data Figure 3.**
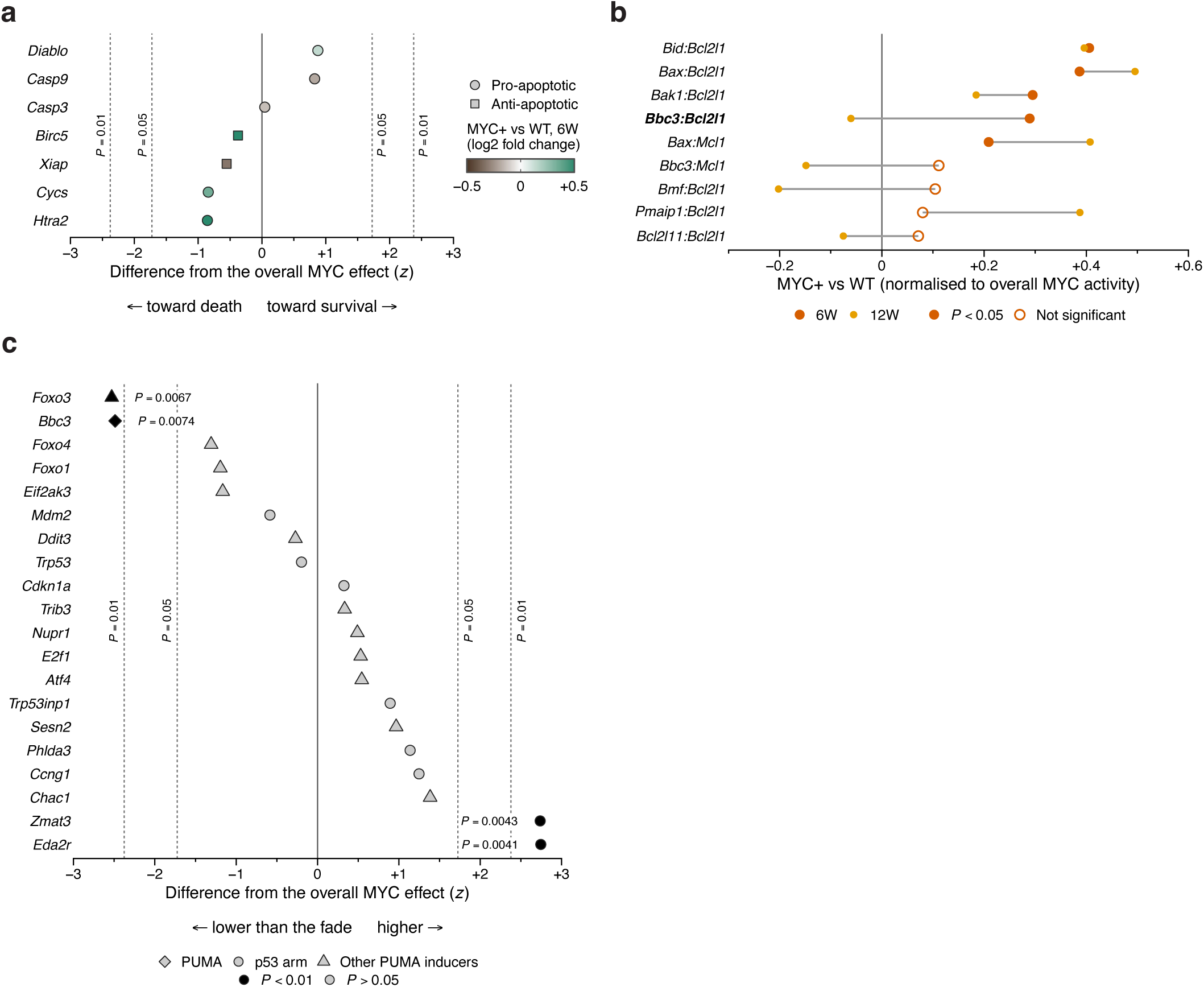
**a**, Downstream apoptotic genes ranked by the distance (z) of their 12W Myc effect from the overall attenuation of Myc’s effect, as in Fig. 1h. Fill, Myc+ versus WT log₂ fold change at 6W. **b**, Myc+ versus WT change in Bcl-2 family expression ratios (log₂) at 12W and at 6W multiplied by 0.43, the slope of the overall change of all ratios excluding *Bbc3:Bcl2l1*. Filled, 6W *P* < 0.05; open, not significant (linear model of the log₂ ratio on age × genotype across 24 mice, genotype term at 6W, two-sided t-test, unadjusted); the 12W values were not tested. **c**, Regulators of *Bbc3* (PUMA) ranked by the distance (z) of their 12W Myc effect from the overall attenuation of Myc’s effect, as in Fig. 1h, signed by direction (negative, lower than predicted). Diamond, *Bbc3* (PUMA); circles, *Trp53* and p53 targets; triangles, other PUMA inducers; black, two-sided empirical *P* < 0.01; grey, *P* > 0.05. *n* = 6 mice per group.

**Extended Data Figure 4.**
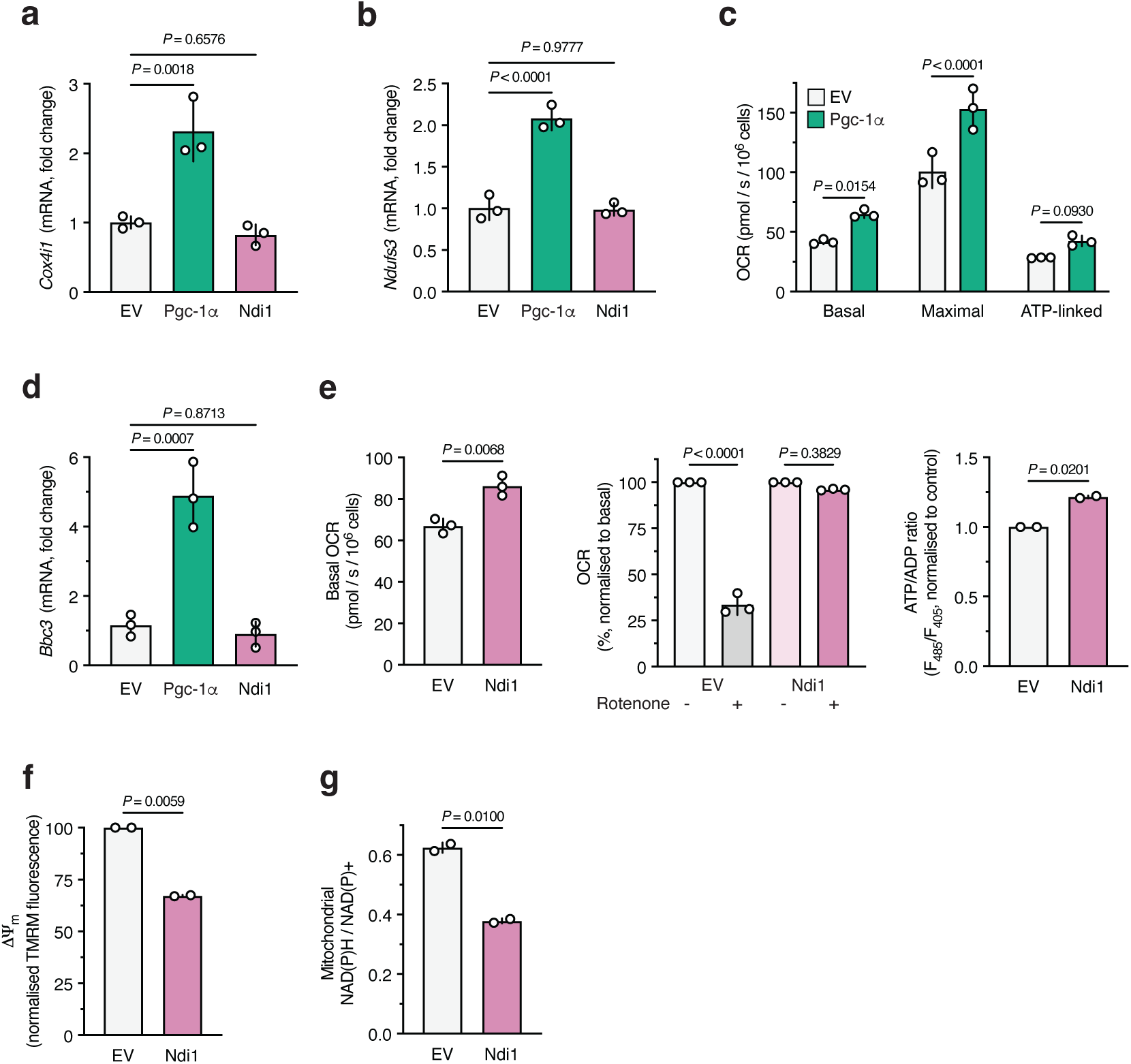
**a**, *Cox4i1* mRNA in MYAZ cells carrying an empty vector (EV), Pgc-1α or Ndi1, as fold change relative to EV (RT–qPCR). **b**, *Ndufs3* mRNA, as in **a**. **c**, Oxygen consumption rate (OCR) of MYAZ cells carrying EV or Pgc-1α: basal, maximal and ATP-linked values are shown (see Methods); P(q), two-way repeated-measures ANOVA with the Benjamini–Hochberg procedure. **d**, *Bbc3* mRNA, as in **a**; P, one-way ANOVA with Tukey’s multiple comparisons test. **e**, Left, basal OCR of MYAZ cells carrying EV or Ndi1. Middle, OCR without (−) or with (+) rotenone, as a percentage of each line’s basal rate; P, two-way ANOVA with Tukey’s multiple comparisons test. Right, ATP/ADP ratio (F₄₈₅/F₄₀₅, Perceval fluorescence, see Methods), normalised to EV. **f,** Mitochondrial membrane potential (ΔΨm) of the same lines, TMRM fluorescence normalised to EV. **g**, Mitochondrial NAD(P)H/NAD(P)⁺ redox ratio (for procedure see Methods) of the same lines. Bars show the mean, +/- standard deviation and dots individual biological replicates; *n* = 3. P, one-way ANOVA with Dunnett’s test against EV in **a** and **b**, and an unpaired t test with Welch’s correction in **e** (left and right), **f** and **g**.

**Extended Data Figure 5.**
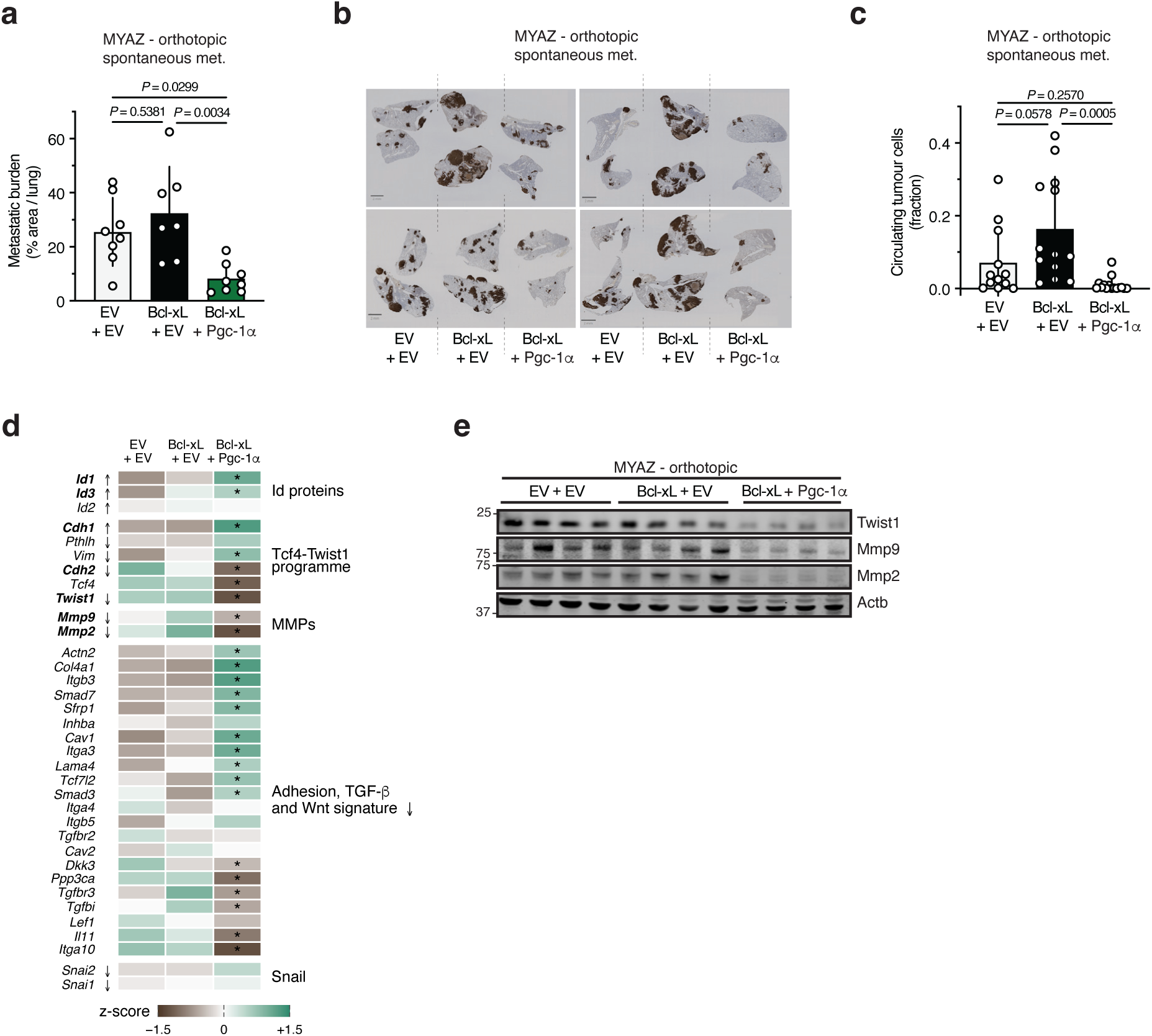
**a**, Spontaneous lung metastasis from orthotopic tumours of MYAZ cells carrying EV + EV, Bcl-xL + EV or Bcl-xL + Pgc-1α, as the percentage of lung area; *n* = 7-8 mice; P, one-way ANOVA with Tukey’s multiple comparisons test. **b**, Representative lungs of the groups, metastasis stained with an anti-GFP antibody, scale bar = 1mm. **c**, Circulating tumour cells in mice carrying orthotopic tumours of the lines in **a**, as a fraction of all cells; *n* = 12-15 mice; P, one-way ANOVA with Tukey’s multiple comparisons test. **d**, Expression of 35 genes selected from studies in which PGC-1α restrains migration or invasion independently of mitochondrial biogenesis, in orthotopic tumours of MYAZ cells carrying EV + EV, Bcl-xL + EV or Bcl-xL + Pgc-1α (*n* = 7 tumours per group). Genes are grouped as Id proteins^27,28^, the Tcf4–Twist1 epithelial–mesenchymal programme^28,29^, matrix metalloproteinases (MMPs), the adhesion, TGF-β and Wnt signature repressed by PGC-1α in melanoma^27^, and Snail^30^. Tiles, group means of variance-stabilised expression z-scored per gene across the 21 tumours. Arrows, the change predicted for Bcl-xL + Pgc-1α tumours by the cited studies, gene by gene, and for the signature as a set; asterisks, Bcl-xL + Pgc-1α different from at least one control group (DESeq2 Wald test, independent hypothesis weighting (IHW)-adjusted *P* < 0.05); bold gene names, a change in the predicted direction (IHW-adjusted *P* < 0.05 against at least one control group and no significant change in the opposite direction against the other), for genes outside the signature. The signature, tested as a set (fgsea on the DESeq2 Wald statistic): normalised enrichment score +0.90 against Bcl-xL + EV (P = 0.61) and +0.84 against EV + EV (P = 0.70). **e**, Immunoblots of Twist1, Mmp9 and Mmp2 in orthotopic tumours of the lines in **a**; Actb, loading control; markers in kDa (*n* = 3, representative blot shown). In **a** and **c**, bars show mean ± standard deviation and dots individual mice.

**Extended Data Figure 6.**
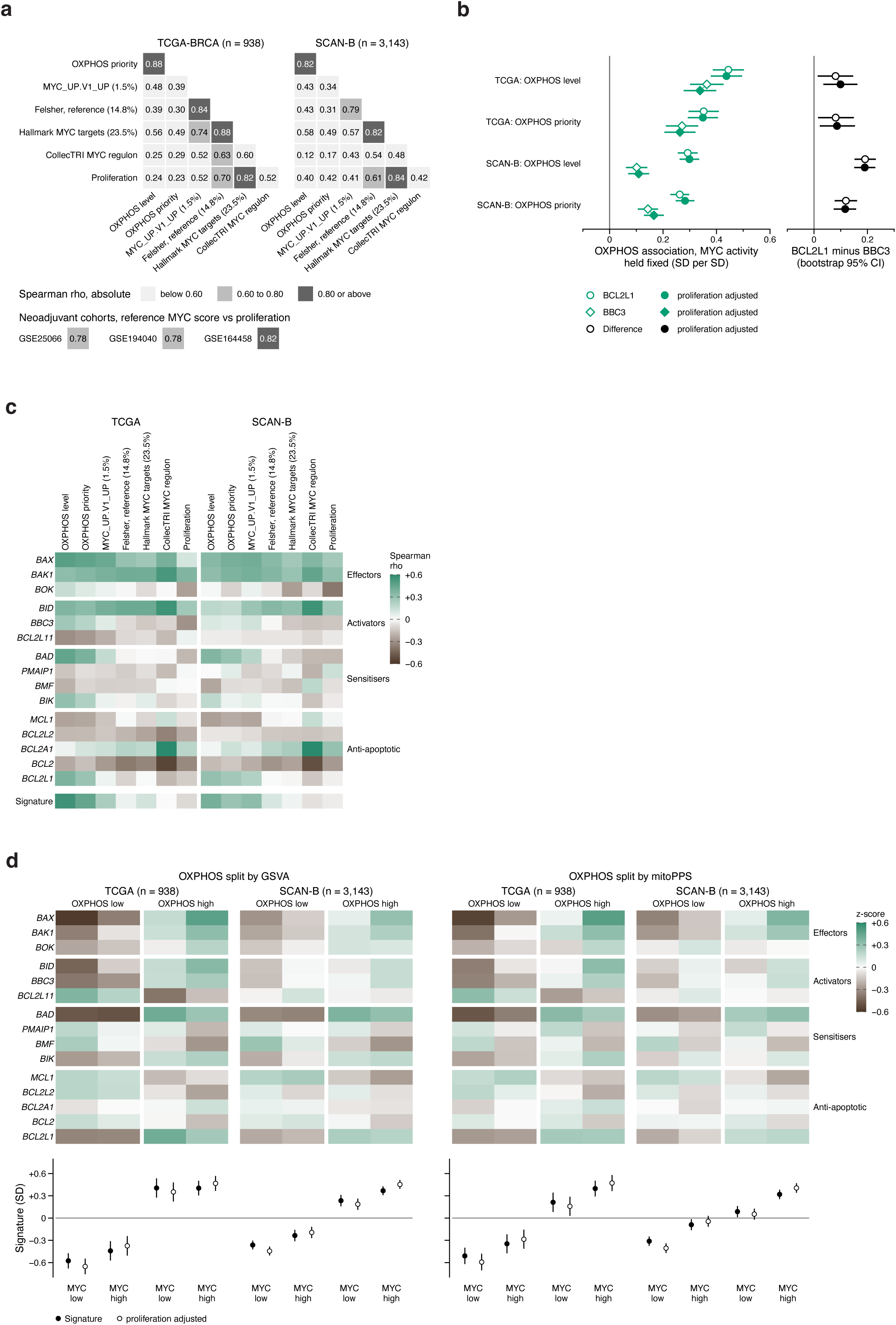
**a**, Spearman correlations among the two OXPHOS scores, four MYC activity scores and the proliferation score in TCGA-BRCA (*n* = 938) and SCAN-B (*n* = 3,143); each MYC activity score is labelled with the percentage of its genes in proliferation gene sets. Shading, the absolute correlation in the three bands shown. Below, the correlation between the reference MYC activity score and proliferation in the three neoadjuvant cohorts. **b**, Association of *BCL2L1* and of *BBC3* with OXPHOS, with MYC activity held fixed, and the difference between them, in each cohort (n as in **a**) on OXPHOS level and on OXPHOS priority; open symbols, without a proliferation term; filled symbols, proliferation adjusted; bars, 95% confidence intervals, and for the difference bootstrap intervals. **c**, Unadjusted Spearman correlations of the fifteen genes of Fig. 4e and of the signature with all seven measures, in both cohorts; rows, groups and colours as in Fig. 4e. **d**, The fifteen genes across the four MYC × OXPHOS groups of tumours, with OXPHOS split by GSVA (left) and by mitoPPS (right), in both cohorts (n as in a). Cells, adjusted group means in within-cohort standard deviations (z-score), from a linear model with group and intrinsic subtype, and with tumour purity and leukocyte fraction in TCGA-BRCA; rows, groups and colours as in Fig. 4e. Below, the signature in the same groups: filled, the same model; open, proliferation adjusted; bars, 95% confidence intervals.

