## Supplementary Table 1 for "Mitochondrial respiration constrains MYC-driven mammary tumourigenesis"

### Supplementary Table 1 Antibodies

| Antibody | Source |
| --- | --- |
| B-actin (ms) | Cell Signalling Technologies #3700 |
| B-actin (rb) | Cell Signalling Technologies #4970 |
| Bax 6A7 | Invitrogen MA5-47766 |
| Bcl-2 | Proteintech, 26593-1-AP |
| Bcl-xL | Cell signalling Technologies #2762 |
| Bim (C34C5) | Cell Signalling Technologies #2933 |
| BrdU | BD Biosciences, 347580 |
| c-MYC [Y69] | Abcam, ab32072 |
| Cleaved caspase 3 | Cell Signaling Technologies, #9664 |
| Cleaved PARP (Asp214)(D64e10) | Cell signaling Technologies, #5625 |
| Cytochrome C [EPR1327] | Abcam, ab133504 |
| E-cadherin (24E10) | Cell Signalling Technologies #3195 |
| Flag tag (D6W5B) | Cell Signalling Technologies #14793 |
| Gapdh (D16H11) | Cell Signalling Technologies #5174 |
| Hexokinase II [EPR20839] | Abcam, ab209847 |
| Ki67 | Abcam, ab15580 |
| Lat1 | 2BScientific, KAL-KE026 |
| Ndufs3 [EPR12781] | Abcam, ab183733 |
| Nrf1 [EPR5554(N)] | Abcam, ab175932 |
| OmoMyc | Cancertools, #153657 |
| Oxphos cocktail | Abcam, ab110413 |
| $p16^{INK4a}$ | Abcam, ab211542 |
| $p19^{ARF}$ | Abcam, ab80 |
| p21 | Abcam, ab109199 |
| p53 | Leica, P53-DO7-L-CE |
| p-Akt (Ser473) (D9E) | Cell Signalling Technologies #4060 |
| p-Erk (Thr202/Tyr204)(197G2) | Cell Signalling Technologies #76939 |
| Puma | Proteintech, 55120-1-AP |

| | |
|---|---|
| Tomm20 | Abcam, ab186735 |
| Total Akt (40D4) | Cell Signalling Technologies #2920 |
| Total Erk (Erk1/2) (3A7) | Cell Signalling Technologies #9107 |
| Twist1 [10E4E6] | Abcam, ab175430 |
| Vinculin [EPR8185] | Abcam, ab129002 |
