## Supplementary Table 2 for "Mitochondrial respiration constrains MYC-driven mammary tumourigenesis"

### Supplementary Table 2. Plasmids

| Plasmid | Source |
| --- | --- |
| FUW-tetO-hMYC | Rudolf Jaenisch (Addgene plasmid # 20723) |
| rtTA-N144 | Andrew Yoo (Addgene plasmid # 66810) |
| pLenti PGK Blast V5-LUC (w528-1) | Eric Campeau & Paul Kaufman (Addgene plasmid # 19166) |
| pSpCas9(BB)-2A-GFP (PX458) | Feng Zhang (Addgene plasmid # 48138) |
| pLV-mitoLbNOX-RFP | Navdeep Chandel |
| pLV-cytoLbNOX-RFP | Navdeep Chandel |
| pM6P-EV | Andy Finch |
| pM6P-Bcl-xL | Andy Finch |
| FUGW-PercevalHR | Gary Yellen (Addgene plasmid # 49083) |
| pMD2.G | Didier Trono (Addgene plasmid # 12259) |
| psPAX2 | Didier Trono (Addgene plasmid # 12260) |
| pCMV-VSV-G | Bob Weinberg (Addgene plasmid # 8454) |
| pUMVC | Bob Weinberg (Addgene plasmid # 8449) |
| pLKO.1 neo | Sheila Stewart (Addgene plasmid # 13425) |
| pLenti-EV-GFP | This study |
| pLenti-Ndi1-GFP | This study |
| pLenti-Nrf1-GFP | This study |
| pLenti-Pgc1a-GFP | This study |
