## Supplementary Table 3 for "Mitochondrial respiration constrains MYC-driven mammary tumourigenesis"

**Supplementary Table 3. qPCR primers and gRNA sequences**

| Gene | Forward (5’ to 3’) | Reverse (5’ to 3’) |
| --- | --- | --- |
| *c-MYC* | CCTTCTCTCCGTCCTCGGAT | TCTTGTTCCTCCTCAGAGTCG |
| *c-Myc* | TTGGAAACCCCGCAGACA | CGGAGTCGTAGTCGAGGTCA |
| *Hprt1* | TGACACTGGCAAAACAATGCA | GGTCCTTTTCACCAGCAAGCT |
| *Slc7a5* | CTGGTCTTCGCCACCTACTT | GCCTTTACGCTGTAGCAGTTC |
| *Slc1a5* | GCCTTCCGCTCTTTTGCTAC | GACGATAGCGAAGACCACCA |
| *β-Actin* | GGCTGTATTCCCCTCCATCG | CCAGTTGGTAACAATGCCATGT |
| *Pgc1a* | AAGTGTGGAACTCTCTGGAACTG | GGGTTATCTTGGTTGGCTTTATG |
| *Tfam* | ATTCCGAAGTGTTTTTCCAGCA | TCTGAAAGTTTTGCATCTGGG T |
| *Bbc3 (Puma)* | AGCAGCACTTAGAGTCGCC | CCTGGG TAAGGGGAGGAGT |
| *Noxa* | GCAGAGCTACCACCTGAGT | CTTTTGCGACTTCCCAGGCA |
| *Cox4i1* | ATTGGCAAGAGAGCCATTTCTAC | CACGCCGATCAGCGTAAGT |
| *Ndufs3* | CTGACTTGACGGCAGTGGATGT | GTGTCAGCTCATCTGCATAGGTC |
| $p19^{ARF}$ | GGG TTT TCT TGG TGA AGT TCG | TTGCCCATCATCATCACC T |
| *p21* | AAC ATC TCA GGG CCG AA | TGCGCTTGGAGTGATAGAAA |
| *Nrf1* | AGC ACG GAG TGA CCC AAA C | TGTACGTGGCTACATGGACCT |
| *CytC* | CCA AAT CTC CAC GGT CTG TTC | ATCAGGGTATCCTCTCCCCAG |

| Gene | Sequence (5’ to 3’) |
| --- | --- |
| *Cdkn2a g1* | GGGAACGTCGCCCAGACCGA |
| *Cdkn2a g2* | CTCGACTTGGCCCAAGAGCG |
| *Cdkn2a g3* | GGAACGTCGCCCAGACCGAC |
| *Cdkn2a g4* | GTGCGATATTTGCGTTCCGC |
| Non-targetting g1 | GCGAGGTATTCGGCTCCGCG |
| Non-targetting g2 | CCGCGCCGTTAGGGAACGAG |
