## Supplementary Table 4 for "Mitochondrial respiration constrains MYC-driven mammary tumourigenesis"

**Supplementary Table 4.**
**Human cohorts: source, data as deposited and number of tumours analysed[#].**

| Dataset | Source and accession | Data as deposited | n analysed |
| --- | --- | --- | --- |
| TCGA-BRCA RNA-seq[1] | GDC STAR counts through the UCSC Xena GDC hub; open access | log2(count + 1), GENCODE v36 | 938 of 1,095 primary tumours |
| TCGA-BRCA covariates | PAM50 subtype[2], aneuploidy score and fraction genome altered from cBioPortal (brca_tcga_pan_can_atlas_2018); ABSOLUTE purity[3] and leukocyte fraction[4] from the GDC PanCanAtlas files; open access | clinical and genomic annotation | 938 |
| TCGA-BRCA copy number[5] | ISAR-corrected GISTIC2 calls from the GDC PanCanAtlas files; open access | thresholded gene-level calls | 1,043 |
| SCAN-B[6] | GEO GSE202203; open access | StringTie gene counts | 3,143 of 3,207 |
| I-SPY2[7] | GEO GSE194040; open access | Agilent arrays, gene-level log2, ComBat-adjusted | 988 (319 pCR) |
| BrighTNess[8,9] | GEO GSE164458; open access | RNA-seq, log2 | 482 (236 pCR) |
| Hatzis et al.[10] | GEO GSE25066; open access | Affymetrix HG-U133A, normalised | 465 of 508 (93 pCR) |
| METABRIC[11] | Synapse syn1757063; controlled access | arrays, log2, median-centred per gene | 1,981 (623 breast-cancer deaths) |

[#]The TCGA files were retrieved on 28 August 2026, the neoadjuvant series on 30 August 2026 and SCAN-B on 31 August 2026. In GSE25066, patients with incomplete data and the five HER2-positive patients were excluded, probes annotated to a single gene were kept and each gene was represented by its probe of highest mean expression. In TCGA-BRCA, the 157 tumours lacking a PAM50 subtype, an ABSOLUTE purity estimate or a leukocyte fraction were excluded, as were the 64 SCAN-B tumours lacking a PAM50 subtype.

**Genes scored per cohort†**

| Cohort | OXPHOS subunits (of 89) | Reference MYC (of 61) | Proliferation (of 318) |
| --- | --- | --- | --- |
| TCGA-BRCA | 88 | 61 | 316 |
| SCAN-B | 88 | 61 | 316 |
| I-SPY2 | 88 | 61 | 317 |
| BrighTNess | 88 | 61 | 316 |
| Hatzis et al. | 74 | 47 | 302 |
| METABRIC | 69 | 59 | 293 |

†The number of genes of each set found in the expression matrix analysed, after symbol matching through the MitoCarta3.0 synonyms. Genes not scored were absent from that matrix or constant across samples.
